# A human lung neuroendocrine cell atlas reveals cellular and regional diversity and injury-primed progenitors

**DOI:** 10.64898/2026.11.26.766845

**Authors:** Helen Zhang, Parth Arora, Daniel Chambless, Ahmad Salehi, Christin S. Kuo

## Abstract

Although single cell atlas projects have generated molecular profiles of millions of human cells and defined thousands of molecular types, determining their 3D cellular structures, locations, and functions within intact organs remains a major challenge. We created the first systematic histologic and spatial atlas of a human lung cell type, pulmonary neuroendocrine cells (PNECs), sparse neuroepithelial cells serving important roles in airway sensing, inflammation, regeneration, and tumorigenesis. Mapping across the entire bronchoalveolar tree identified 18 PNEC morphotypes, most not previously recognized, including neuron-like cells with elaborate extensions. The striking morphotype and molecular differences across regions are radically different from mouse and appear tailored to the physiologic function of distinct anatomic zones. The first human PNEC progenitors identified here were exposure-induced, region-specific, and morphotype-selective. Our framework integrating organ-wide molecular and functional data advances understanding of human PNEC physiology and disease and can be readily extended to other cell types and organs.

## INTRODUCTION

Large scale single cell RNA sequencing efforts have created molecular cell atlases for nearly every organ^1–6^. However, linking molecularly defined cell types to their precise cellular contexts and anatomical locations remains an important yet formidable challenge, especially for large organs. This challenge was partially addressed in generating the Allen Brain Cell Atlas, a comprehensive reference map that integrated single cell transcriptomics and spatial transcriptomics to link molecularly defined cell types to their precise contexts and locations throughout the mouse brain^7^. This required a large investment (∼$100M) and institute of scientists and staff with extensive robotics, advanced imaging abilities, and computational infrastructure. This level of cellular and anatomical precision has not been achieved for human organs largely due to their large size and the corresponding large number of sampling fields and associated costs required for spatial profiling across an entire organ. Creating such maps for human organs is needed to realize the transformative potential of molecular cell atlases in elucidating human physiology and disease^8,9^.

Mapping single cell data throughout a human organ at cellular resolution is particularly challenging for rare and diverse cell populations, and especially important for those that have not been intensively studied because of their scarcity. Although animal models, notably the mouse, offer powerful genetic tools for marking and studying the corresponding cell populations^10–14^, translating insights from these models to human physiology is often problematic because human organs differ profoundly from those of mice in scale and commonly also anatomy, cellular composition, physiology, and environmental context. Among the dozens of diverse lung molecular cell types, pulmonary neuroendocrine cells (PNECs) have been among the most challenging to isolate and study because of their scarcity, fragile neuron-like structures (see below) and molecular diversity^15^. Consequently, they are barely represented in large-scale atlases such as Human Lung Cell Atlas^2^ and Human BioMolecular Atlas Program (HuBMAP)^16,17^.

PNECs are specialized neurosensory epithelial cells scattered along the airways. They are thought to monitor diverse chemical, mechanical, and biological aspects of the airway environment and signal this sensory information through neuropeptides and neurotransmitters locally within the lung and to other organs, most prominently the brain through innervating sensory neurons^15,18–21^. PNECs are often solitary sensors but they can also be organized in clusters of several dozen PNECs in neurosensory organs called neuroepithelial bodies (NEBs) that form by convergent migration (“slithering”) of PNEC progenitors to specific sites such as bronchial branch points in mice^22^. In addition to their function as airway sentinels, a subset of PNECs (called NE^stem^) in mice have been shown to serve as facultative stem cells that proliferate after severe airway injury to form large clonal patches of airway epithelium as part of the normal physiologic repair program^23^. This stem cell function is triggered by an injury-activated autocrine signal, insulin-like growth factor (Igf)^24^. NE^stem^ proliferation can be permanently activated by deletion of tumor suppressors retinoblastoma (Rb1) and Trp53 in mice^25,26^, modeling small cell lung cancer (SCLC), one of the deadliest and recalcitrant cancers and the most aggressive lung neuroendocrine neoplasm.

There are a great variety of other pulmonary neuroendocrine neoplasms and hyperplasias with exceptionally diverse histologic and molecular features^27,28^ and a broad range of clinical presentations and trajectories that have made them notoriously difficult to classify and manage^29,30^. Increased numbers of PNECs are also the primary distinguishing pathologic feature of several prominent but poorly understood pediatric and adult respiratory diseases with distinct clinical, histologic, and molecular features such as neuroendocrine cell hyperplasia of infancy (NEHI)^31^ and diffuse idiopathic pulmonary neuroendocrine cell hyperplasia (DIPNECH)^32,33^ in adults. Curiously, each of the neuroendocrine proliferative disorders has a proclivity to form at distinct anatomic regions throughout the bronchioalveolar tree (see below), suggesting they have distinct cellular origins.

Despite their physiological and clinical significance, normal human PNECs remain poorly defined in their native tissue context^34,35,15^, including their histological diversity, anatomic distribution, physiological functions, and stem cell activity. And, while only small numbers of human PNECs have been captured for single cell transcriptomics, the available profiles revealed tremendous molecular diversity that highlights their remarkable sensory and signaling capabilities^15^ but left unresolved where such capabilities are deployed along the bronchoalveolar tree. Here, we describe a systematic approach for three-dimensional visualization and mapping of individual PNECs along the full bronchoalveolar tree. The ascertained human PNEC atlas showed that PNECs are distributed throughout the tree and at a similar low density, but with exceptional histological diversity and striking differences in the regional distribution of the 18 identified PNEC morphotypes that define three PNEC zones along the tree. Integration of the atlas with newly acquired, region-specific PNEC single cell transcriptomic profiles show a similar regionalization of PNEC sensory and signaling abilities that appears tailored to regional anatomy and physiology. Integration with an analysis of PNEC proliferation revealed chronic exposure and injury-primed PNEC proliferative/progenitor activity that also showed striking regional selectivity and morphotype selectivity. Our human PNEC atlas provides a cellular and molecular foundation for elucidating human PNEC physiology, progenitor function and disease, with cellular structures, zonation, and sensory and progenitor functions that are so provocative and strikingly different from mice that they could not have been anticipated. This demonstrates the importance and power of creating a comprehensive map of a rare cell type in a human organ, and our approach can be readily extended to other cell types and other organs.

## Results

### Strategy for systematic mapping of PNECs across the human bronchial tree

PNECs are exceedingly rare and dispersed in the human lung, and their morphological diversity and distribution along the airways is unknown. To determine their morphologies and distribution, immunostained PNECs were visualized by high-resolution confocal fluorescence imaging of classical and precision cut lung slices prepared from excised tissue from each anatomic bronchial segment of freshly procured donor lungs not matched for transplant (Fig. 1A). Only healthy adult lungs (n=10) were initially considered, screened by clinical history, lab studies, and chest imaging to exclude chronic smoking, inflammation, edema, or other signs of injury (Table 1). Intact lung lobes were gently inflated and fixed prior to sectioning to preserve airway architecture and PNEC morphology, especially important for the delicate bronchioles and alveoli that otherwise collapse and compromise detection of PNECs and their morphology. Classic human PNEC markers (gastrin releasing peptide (GRP), calcitonin, chromogranin A (CHGA)) and a recently identified marker (SLC35D3) were used with signal amplified by fluorescence immunohistochemistry (IHC) to sensitively detect PNECs and their full structures.

**Figure 1.**
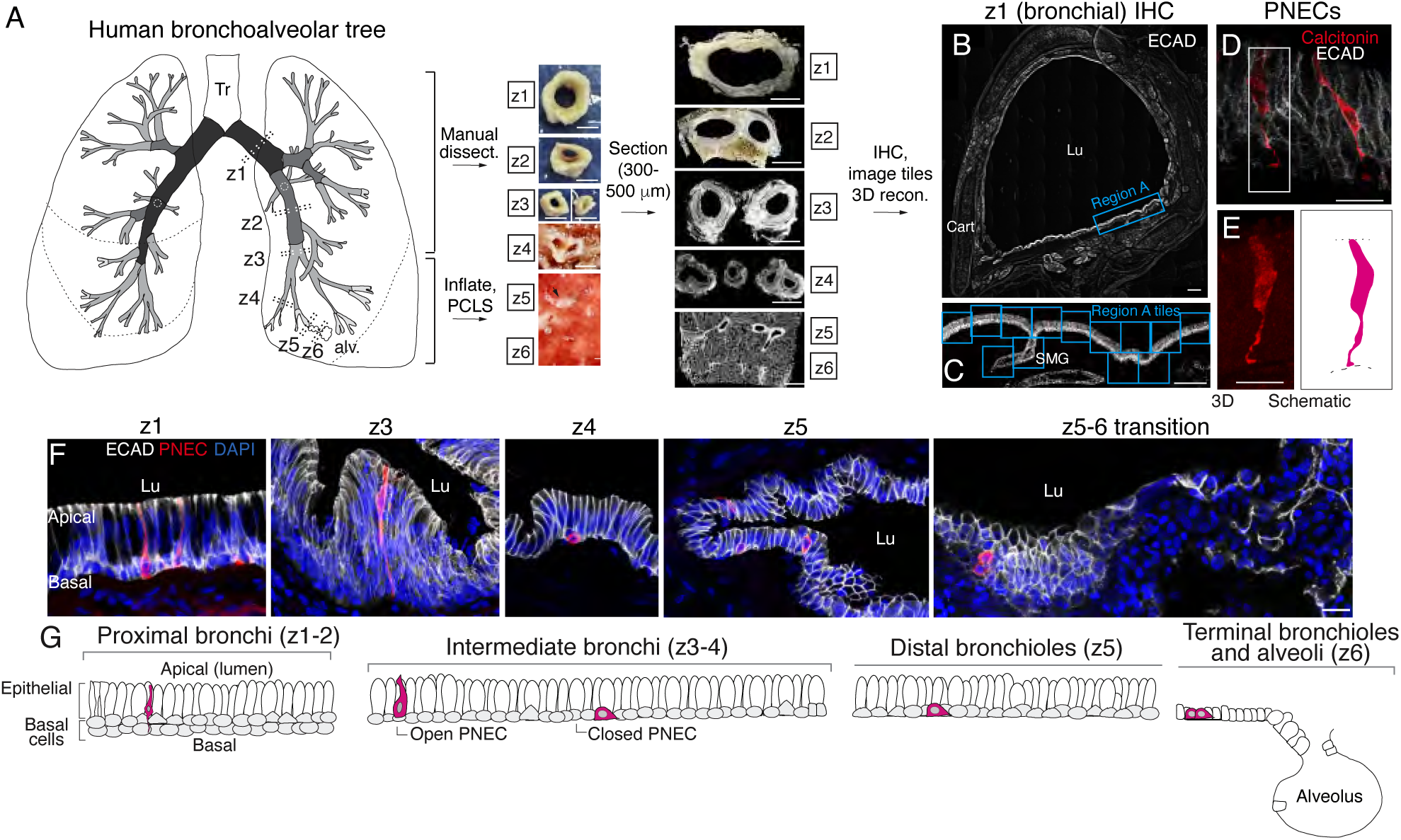
Strategy to map rare, human pulmonary neuroendocrine cells (PNECs) and quantify their normal regional abundance. (A) Left, schematic indicating the six zones corresponding to anatomic segments of human bronchoalveolar tree. Dashed lines, excised regions from each zone (z): z1, dark gray; z2, medium-dark gray; z3, medium-light gray; z4, light gray; z5, terminal bronchiole and z6, alveolar zones were inflated with agarose prior to generating slices and embedding. Middle, photos of excised from each zone; Right, lung sections (300-500 μm thickness) from indicated zones. Precision cut lung slice (PCLSs) prepared from z5 - z6. Scale bar, 5 mm. (B) Representative cross-sectional micrograph of a human bronchus. Note presence of sub mucosal glands (SMGs), cartilage (Cart.), and epithelium visualized by fluorescence immunohistochemistry (IHC); E-cadherin, ECAD (white); lumen (Lu); Scale, 1 mm. (C) Close-up of boxed Region A in panel B. Each blue box represents a stack of 20-150 high-resolution images acquired at 0.5-0.75 μm intervals. Scale bar, 0.2 mm. (D) Single optical plane of human bronchial surface epithelium with two classic PNECs expressing calcitonin (red). Scale bar, 20 μm. (E) Three-dimensional (3D) reconstruction of boxed human PNEC in panel D. (F) Representative micrographs of human bronchial epithelium within each of the six zones of human airway. PNECs detected by fluorescence IHC: gastrin-releasing peptide (GRP; red) or calcitonin (red); E-cadherin (ECAD, white). (G) Schematics corresponding to each of the three regions of human airway: proximal, intermediate, and distal. See Fig. S1 for donor level quantification data from systematic quantification of proximal vs. distal regions.

**Table 1.** Donor characteristics.

| **Donor** | **Age** | **Sex** | **Smoke** | **Race** | **Lung disease** | **Other clinical history** | **Lung regions (acquired)** | **Source** |
|---|---|---|---|---|---|---|---|---|
| D039 | 61 | F | N | Black | None | None | RUL, LL | DNW |
| D043 | 59 | M | N | White | None | None | RUL | DNW |
| D052 | 58 | M | N | Hispanic | None | COVID-19+ on admission | LLL | DNW |
| D059 | 60 | M | N | NS | None | None | RML | DNW |
| D109 | 48 | F | N | NS | None | None | Bilateral lungs | DNW |
| D115 | 23 | M | N | NS | None | Death by accident | LLL | DNW |
| D118 | 39 | M | N | NS | None | Death by accident | Bilateral lungs | DNW |
| D124 | 58 | F | N | NS | None | None | Bilateral lungs | DNW |
| D125 | 51 | F | N | White | HBV | None | Bilateral lungs | DNW |
| D129 | 64 | M | N | NS | None | Drug and alcohol exposure | Bilateral lungs | DNW |
| D133 | 64 | M | N | NS | None | No pulmonary disease | Bilateral lungs | DNW |
| D137 | 76 | M | N | White | None | Hypertension, Death due to cardiovascular event | Bilateral lungs | DNW |
| D138 | 50 | M | N | White | None | None | Bilateral lungs | DNW |
| D139 | 41 | M | N | NS | None | None | Bilateral lungs | DNW |
| D141 | 55 | F | N | NS | None | None | Bilateral lungs | DNW |
| D142 | 19 | M | N | NS | None | None | Bilateral lungs | DNW |
| D081 | 43 | F | N | White | Carcinoid | Pulmonary neuroendocrine tumor | Distal- RUL | Thoracic surgery |
| D093 | 60 | F | N | NS | Carcinoid | COVID-19 1 month prior | Distal- LLL | Thoracic surgery |
| D100 | 69 | F | N | Asian | Adenocarcinoma | None | Distal- LLL | Thoracic surgery |
| D101 | 79 | F | N | NS | Adenocarcinoma | No pulmonary disease | LLL | Thoracic surgery |
| D114 | 35 | M | N | NS | Carcinoid | Prostate cancer, liver metastasis, bronchiectasis | Distal- LUL | Thoracic surgery |
| D120 | 67 | F | NA | White | Carcinoid | Infection history | RLL | Thoracic surgery |
| D089 | 49 | M | Y | White | None | Recovered on EVLP circuit | RML | DNW |
| D095 | 46 | M | Y | White | None | None | LLL, LUL | DNW |
| D096 | 61 | M | Y | White | Diabetes, HTN | Death due to cardiovascular event | LUL | DNW |
| D098 | 62 | F | Y | NS | None | 20 pack-years smoking | Bilateral lungs | DNW |
| D103 | 35 | F | Y | White | Bilateral anthracosis | None | Distal- LLL | DNW |
| D116 | 24 | M | Y | NS | Diffuse, bilateral anthracosis | Death by accident | Bilateral lungs | DNW |
| D122 | 63 | M | Y | Asian | None | Death due to asphyxiation, 25 pack-years smoking | RML | DNW |
| D123 | 46 | M | Y | Hispanic | None | 15 pack-years smoking | Bilateral lungs | DNW |
| D127 | 55 | M | Y | Hispanic | None | 100 pack-years smoking | Bilateral lungs | DNW |
| D134 | 30 | M | Y | NA | None | Drug exposure, anthracosis | Bilateral lungs | DNW |
| D140 | 39 | F | Y | White | None | None | Bilateral lungs | DNW |
| D077 | 28 | M | Y | White | Carcinoid | None | Distal- LLL | Thoracic surgery |

DNW (Donor Network West), NS (not specified), NA (not available)

**Table 2.** Classification criteria for human PNECs.

| **Morphotype (descriptive term)** | **Distinguishing features and histologic variations\*** |
|---|---|
| PNEC1 (columnar) | No extensions: soma above a basal epithelial layer (PNEC1<sup>a</sup>) or located along the basal epithelial layer (PNEC1<sup>b</sup>) |
| PNEC2 (flask) | Single extension: (PNEC2<sup>a</sup>) short, wide apical projection with flared terminal (PNEC2<sup>b</sup>) longer, slender projection |
| PNEC3 (reverse flask) | Single projection extending towards the basement membrane: Extensions may vary as shown in (PNEC3<sup>a</sup>) shorter extension and with broader basal contact (PNEC3<sup>b</sup>) long, thin extension |
| PNEC4 (pyramidal) | Triangular cell soma located along the basal surface: (PNEC4<sup>a</sup>) thick apical extension (PNEC4<sup>b</sup>) single, fine, apical extension |
| PNEC5 (bipolar) | Single apical and basal extension with varying extension morphologies: (PNEC5<sup>a</sup>) single, thin, basal extension; (PNEC5<sup>b</sup>) single, thin apical extension |
| PNEC6 (complex, branched, unilateral extensions) | Single basal and single lateral projection: (PNEC6<sup>a</sup>) branched lateral projection (PNEC6<sup>b</sup>) lateral extension originating from cell soma |
| PNEC7 (complex, branched, bilateral extensions) | Apical, basal, and bilateral extensions: (PNEC7<sup>a</sup>) with flared terminal extensions that resemble pedestals (PNEC7<sup>b</sup>) bilateral extensions without flared terminals |
| PNEC8 (complex, multiple apical) | Two or more apical extensions: (PNEC8<sup>a</sup>) two apical extensions with multiple basal extensions (PNEC8<sup>b</sup>) two apical extensions with a single basal extension |
| PNEC9 (complex branched) | Multiple, branched extensions with complex branching: (PNEC9<sup>a</sup>) branched bilateral basal extensions, and a single apical extension; (PNEC9<sup>b</sup>) branched basal extensions and single apical extension |
| PNEC10 (guardian) | Basal extensions surrounding: (PNEC10<sup>a</sup>) single non-PNEC |
| PNEC11 (complex guardian) | Basal projections surrounding two or more neighboring non-PNECs (PNEC11<sup>a</sup>) PNEC with basal extension surrounding two non-PNECs (PNEC11<sup>b</sup>) PNEC soma along the basement membrane and single extension snaking around multiple basal non-PNEC nuclei |
| PNEC12 (traversing) | At least one extension greater than 40 mm away from the PNEC soma which takes a tortuous course often through several planes: (PNEC12<sup>a</sup>) PNEC with two apical contacts, including one apical extension which takes a winding path to the airway lumen; and (PNEC12<sup>b</sup>) a single, branched extension which emerges from the cell soma and contacts basement membrane greater than 40 mm and greater than 2 cells away. |
| PNEC13 (basaloid) | Small, round cell (PNEC13<sup>a</sup>) without extensions or (PNEC13<sup>b</sup>) with simple extensions (no branching) |
| PNEC14 (complex closed) | Closed cells with distinct extensions: (PNEC14<sup>a</sup>) extension branches and thickens at the basement membrane; (PNEC14<sup>b</sup>) pyramidal cell soma with extension surrounding neighboring non-PNEC (‘guardian’ – like) |
| PNEC15 (Mini-clusters, open) | Composed of simple, open PNECs (< 10 PNECs/cluster) |
| PNEC16 (Mini-clusters, closed) | Composed of simple, closed PNECs (< 10 PNECs/cluster) |
| PNEC17 (PNECB, open) | Composed of simple, open PNECs (> 10 PNECs/cluster) |
| PNEC18 (PNECB, closed) | Composed of simple, closed PNECs (>10 PNECs/clusters) |
| Hybrid | Both mini clusters and NEBs could be composed of mixed open and closed simple PNECs (Fig. S2A) |

\*Variations in morphologies within each class and additional examples in Figure S2.

The diameter and surrounding architecture of the adult human airway differ greatly along the bronchial tree – from the 10-12 mm diameter proximal cartilaginous, gland-rich bronchi to the distal < 0.5 mm cartilage- and gland-free bronchioles surrounded by alveoli (Fig. 1A,B). For our analysis, we divided the bronchial tree into six proximal-distal zones (z) grouped into three regions, which correspond to the classical anatomic domains as follows: zones z1-z3 spanned mainstem bronchi and lobar segmental and sub-segmental bronchi; zones z4-z5 spanned distal airway architecture of the bronchioles; zones z5 corresponded to distal-terminal bronchioles and z6 to the alveolar region (Fig. 1F,G, S1A - C). To capture full three-dimensional morphologies of PNECs at high-resolution in each airway zone, we systematically acquired tiled images across entire airway segments (Fig. 1B,C). Tiled images (0.5 - 1 μm intervals in z-dimension) of a representative solitary PNEC with classic bipolar morphology in a proximal bronchial airway segment (z1) is shown in Fig. 1D, and its reconstructed 3D structure is shown in Fig. 1E.

The above strategy balances anatomic level data with high-resolution morphologic and molecular data from rare human PNECs. Using this approach, we visualized, reconstructed, and quantified PNECs throughout the entire bronchial surface epithelium (Fig. 1F,G) and associated glandular structures. We reconstructed full cell morphologies of > 800 solitary PNECs (s-PNECs) and >3,000 PNECs in clusters (c-PNECs) and quantified >10,000 PNECs. Although PNEC abundance among epithelial cells was similar in proximal (z1-3) (mean 0.53 ± 0.28% SD) and distal (z4-6) regions (mean 0.59 ± 0.07 SD) (Fig. S1D), mean paired difference 0.067 % points, bootstrap 95% CI [-0.18, 0.30]), and in line with prior overall estimates of human PNEC prevalence (0.41± 0.17%)^34^, this apparent uniformity betrayed extraordinary differences in PNEC morphology and morphotype abundance within and between regions, as detailed in the following sections. It also revealed the presence of previously unknown PNEC morphotypes in sub-mucosal glands (SMGs) and the alveolar region (see below).

### Diverse and complex morphotypes of human solitary PNECs

The distinctive histologic and ultrastructural characteristics of PNECs have been reported in multiple species^36^, but data from adult human lungs is scarce^35^. We identified 14 distinct morphologic classes (“morphotypes”) of human solitary PNECs, including all six previously known (“classical”) morphotypes (Fig. 2A). All the classical morphotypes have simple structures (either without extensions or with a single apical and/or basal extension along the same axis). Classical PNEC morphotypes include columnar PNECs that have a generally uniform cylindric shape that spans the full (apical to basal) epithelium (“open” epithelial structure) (Fig. 2B, PNEC1). We also found the other classical morphotypes including flask-shaped PNECs (PNEC2) with a basal soma and bottleneck-like extension to the apical surface, and PNECs with the opposite apicobasal orientation (PNEC3, “reverse” flask). We identified classical pyramidal cells (PNEC4) that have a basal, widened triangular cell soma and an extension to the apical surface, as well as classical bipolar PNECs (PNEC5) with a central soma and thin projections to the apical and basal surfaces (Fig. 2B). Even among the classical morphotypes, we found interesting variations in extension length, diameter, and terminal structures (Fig. S2A,B). The final classical morphotype we identified were simple basal-like PNECs (Fig. 2F, PNEC13), which attach to the basal surface and lack apical extensions (“closed” epithelial phenotype), resembling traditional airway basal cell morphology except they express PNEC markers.

**Figure 2.**
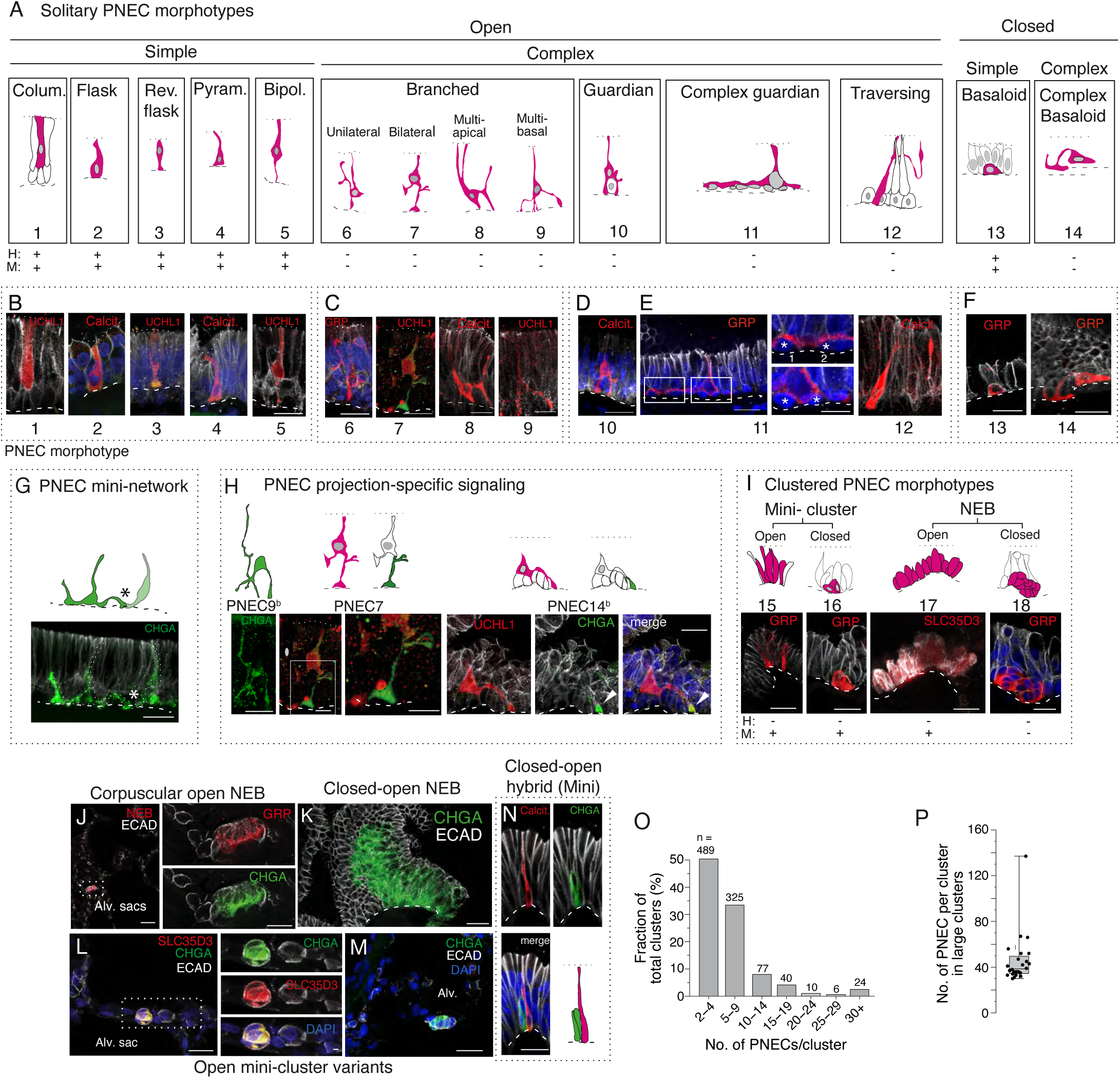
Identification and classification of diverse human solitary and clustered PNEC morphotypes. (A) Schematics of tracings from 3D reconstructions of human PNECs (n = 826 PNECs) classified into 14 solitary morphotypes. Six previously described (+) human (H) or mouse (M) PNEC morphotypes are indicated below corresponding schematic: Columnar (Colum. PNEC1); Flask (PNEC2) Reverse (Rev.) flask (PNEC3); Pyramidal (Pyram. PNEC4); Bipolar (Bipol. PNEC5); Basaloid (PNEC13). (B) Micrographs of simple, open type PNECs detected by fluorescence IHC as indicated in each panel. Classical PNEC markers used in all figures (red): ubiquitin carboxyl-terminal hydrolase L1/UCHL1; calcitonin/Calcit.; GRP. Note variations in classical morphotypes as follows: PNEC3 (Rev. flask) cell with soma at apical surface and extension towards basal layer; PNEC4 (Pyram.) cell with triangular cell soma and a single apical projection; PNEC5 (Bipol.) cell with single diametrically opposed projections that were either slender or broad with tapered tips or blunt terminals (see Fig. S2A for additional variations within each PNEC morphotype class). Scale bar, 20 μm in panels B-N unless otherwise indicated. (C) Complex morphotypes with branched unilateral (PNEC6), bilateral (PNEC7), multi-apical (PNEC8) or multi-basal (PNEC9) extensions. (D) Guardian cell (PNEC10) with single extension contacting apical lumen and with two basal extensions surrounding one non-PNEC epithelial cell. (E) Complex guardian cell (PNEC11) with an elongated projection surrounding 5 basal-layer epithelial cells. Close-up images highlighting individual nuclei of cells 1-3 (asterisks) in the upper panel with cells 4 and 5 located beneath the PNEC soma. Scale bar, 10 μm; Traversing, open, complex PNEC (PNEC12) with 2 apical projections. One takes a tortuous path laterally, turning towards the basal surface, then reverses direction within the epithelium to ultimately reach the apical surface (F) Closed, basaloid PNEC (PNEC13). Complex closed guardian cell (PNEC14) with a bilobed, branched terminal and triangular cell soma. (G) Complex PNECs could contact other PNECs multiple cells away in the epithelium forming a local mini-network; chromogranin A (CHGA); *, point of contact between a complex PNEC lateral extension (dark green cell) and a bipolar PNEC (light green cell). (H) Subcellular distribution of packaging protein, CHGA was either uniform (PNEC9^b^) or distributed to termini of specific projections in both open (PNEC7) or closed complex PNECs (PNEC14^b^) in the left, middle, and right panels, respectively. UCHL1 (magenta); CHGA (green). (I) Micrographs of clustered human PNEC morphotypes and corresponding schematics above. (J) Alveolar NEB (PNEC17) resembled classic, corpuscular open type neuroepithelial bodies (NEBs). (K) Representative large closed-open type NEB cluster at a terminal bronchiole. Note uniform, simple morphology of clustered PNECs. (L) Mini cluster in the interstitium of an alveolus; solute-like carrier 35D (SLC35D3). Close up of boxed region (dotted rectangle) with individual and merged panels, right, Scale bar, 2 μm. (M) Another example of an open type classical NEB. (N) Hybrid cluster with two closed Calcit.- CHGA+ PNECs (green) a single and a single Calcit.+ open flask cell (magenta). (O) Quantification of 971 PNEC clusters in zones 4-6 across 5 donors. (P) Quantification of distribution of large human PNEC clusters with greater than 30 PNECs per cluster.

In contrast to the simple structures of previously known human PNECs, all eight newly identified human PNEC classes had surprisingly complex morphologies with variable numbers and orientations of thin and branched extensions reminiscent of neurons. We classified complex PNEC morphotypes based on whether they had unilateral (PNEC6) or bilateral (PNEC7) extensions that terminated within the epithelial layer, typically with distinctive flared termini (Fig. 2C, S2C); others had multiple extensions that terminated on the apical epithelial surface (PNEC8, “multi-apical”) or, more commonly, the basal surface (PNEC9, “multi-basal”) and these basal extensions often had distinct terminal structures including bulbous ends (Fig. 2C, PNEC9) and arborization (Fig. S2D; PNEC9^b^). Among the complex PNECs with apical extensions, we distinguished rare “traversing” PNECs with exceptionally fine extensions that took a long, winding path around neighboring epithelial cells before terminating at the apical surface (Fig. 2E, PNEC12). The extensive arborizations in complex PNECs could also contact other PNECs within the epithelium, potentially forming local coordinated networks (Fig. 2G).

Among complex PNECs with multiple basal extensions, we distinguished morphotypes in which the extensions wrapped around or were otherwise closely associated with non-PNEC basal cells. We call these “guardian” cells because they appear to serve a guardian or niche function for the basal epithelial cells they enclose (see below). Guardian cells either enclose a single basal cell (Fig. 2D, S2E, PNEC10, “guardian”), or they could have long “snaking” projections that enclosed multiple basal cells, typically three or more (Fig. 2E, PNEC11, “complex guardian”). Some guardian cell basal extensions continued for >50 μm in the epithelium, even reaching the apical surface (Fig. S2F, PNEC11^c^).

The dense core granule packaging protein and signal, CHGA^37,38^ was located at the tips of most branched (PNEC6^c^, PNEC9^e^) and (68%) guardian cell extensions (Fig. S2I). Most complex branched s-PNECs with lateral extensions also distributed CHGA to the tips of basal extensions (Fig. 2H; S2I), but in addition, also to the tips of extensions traversing the epithelium and terminating on other epithelial cells (Fig. 2H, PNEC7). The polarized distribution of CHGA in open type PNECs suggests an ability of these complex PNECs to segregate sensing and signaling to different cellular domains, and this was most prominent in complex PNECs with elaborate arborizations.

Whereas all the above complex PNECs had an open morphology (spanning the apicobasal epithelial layer), we also identified closed PNECs with a complex morphology. These had soma shapes that varied and differed from simple basal-like cells and included triangular profiles, and they bore short and sometimes branched and bilobed cellular extensions with flared terminal projections that could arch over 2-3 neighboring basal cells (Fig. 2F, PNEC14). However, the branched projections of these closed complex PNECs were generally fewer and shorter (<10 μm) than those of open complex PNECs (Fig. S2H, PNEC14^c^, PNEC14^d^). The terminals of the complex, closed PNECs also showed exclusive and intense CHGA expression at bulbous ends of extensions, suggesting polarized secretion to distinct target sites, often multiple cells away (Fig. 2H, S2H, PNEC14^b^).

This morphotype complexity and diversity appears to be a distinctive feature of PNECs. When we similarly visualized another rare and sparsely distributed bronchial epithelial population, ionocytes, which regulate airway surface liquid through ion transport^39^, we found that nearly all ionocytes exhibited simple cuboidal or columnar morphologies (Fig. S2J,K). The ionocytes with projections had only short processes that remained within the epithelial sheet and did not contact either the airway lumen or basal surface (Fig. S2J).

### PNECs form spatially organized open and closed neuroepithelial bodies (NEBs) and miniclusters

In addition to solitary PNECs described above, clusters of PNECs forming tiny sensory organs called neuroepithelial bodies (NEBs) are found in fetal and adult lungs of multiple species^36,40–42^ typically at airway branchpoints^22,43^. Curiously, NEBs are not thought to exist in normal adult human lung, although there have been rare reports in patients of PNEC clusters^44^. In our systematic mapping of the adult human bronchial tree, we identified 971 PNEC clusters comprising >3,000 PNECs across 5 healthy donors (Fig.2O). Unlike the remarkable diversity of solitary PNEC structures observed, clustered PNECs all had simple structures. Mouse NEBs typically contain 25-30 columnar cells, forming domed structures that protrude into the airway lumen^22^. We found such classical NEBs in the human lung, comprised of dozens of simple columnar PNECs, aligned and organized and spanning the apicobasal surface (Fig. 2I, PNEC17, open NEB). Some identified NEBs were larger, and occasional giant NEBs were found comprised of >100 PNECs (Fig. 2K,P). We also found smaller PNEC clusters containing less than 10 PNECs (PNEC15), and indeed such “mini-clusters” and their variants, containing aligned columnar or flask PNECs that spanned the apicobasal surface, were four-times more common than classical NEBs (Fig. 2I, Table S2).

Surprisingly, most of the identified PNEC clusters, ∼80%, had a closed structure (Table S2). Unlike the open clusters, closed clusters were composed of small, round, simple PNECs arranged with different numbers of PNECs (PNEC16, closed mini-clusters vs. PNEC 18, closed NEBs in Fig. 2I) and in different configurations within the epithelial sheet, ranging from densely packed, layered assemblies to sprawling monolayers along the basement membrane (Fig. S2A). Rarely, we found hybrid clusters composed of both open and closed PNECs (Fig. 2N).

In mice, where PNECs have been comprehensively mapped in 3D using sensitive genetic fluorescent PNEC reporter labeling^22,23^, only simple morphologies were identified within intrapulmonary bronchi, with most cells organized as clusters. Thus, mouse and human PNECs differ fundamentally in both cellular morphology and organization. A likely reason that PNEC clusters have not previously been found in adult human lungs is they have an unexpected distribution and require special techniques to preserve airway architecture to allow their visualization, as we describe below.

### Distinct organization and abundance of human PNEC morphotypes across anatomic regions

Systematic anatomic mapping of PNECs has previously been done only in mice, where NEBs were mapped by genetic labeling in vivo of PNECs expressing the transcription factor *Ascl1* in whole mount bronchial tree preparations. Mouse PNECs are found almost exclusively in NEBs that are diametrically opposed at branchpoints of the first three generations of bronchi^22^. Mini clusters and rare solitary PNECs are also found in the adult mouse lung, although not at stereotyped positions. No PNECs are found in mice beyond the fourth airway generation or in the alveolar region. Comparative histology with limited tissue sampling has documented solitary PNECs in the conducting airways of diverse vertebrate lungs, but with NEBs commonly identified only in fetal lungs^27,30,31^.

We quantified the locations of the 18 PNEC morphotypes throughout the bronchial trees of normal human lungs and showed they have a radically different distribution than in mice (n=5, Fig. 3A-E). Although adult human PNECs are widely believed to be exclusively located in the conducting airways, PNECs in fact are distributed throughout the human bronchial tree and extend distally into and throughout the respiratory bronchioles (zone 5) and alveolar region (zone 6) (Fig. 3C-E), and at similar abundance (0.3-0.8% of epithelial cells) throughout (Fig. S1D). This implies that neuroendocrine cell sensing and signaling occurs throughout the human lung, not just in proximal bronchi as in mouse.

**Figure 3.**
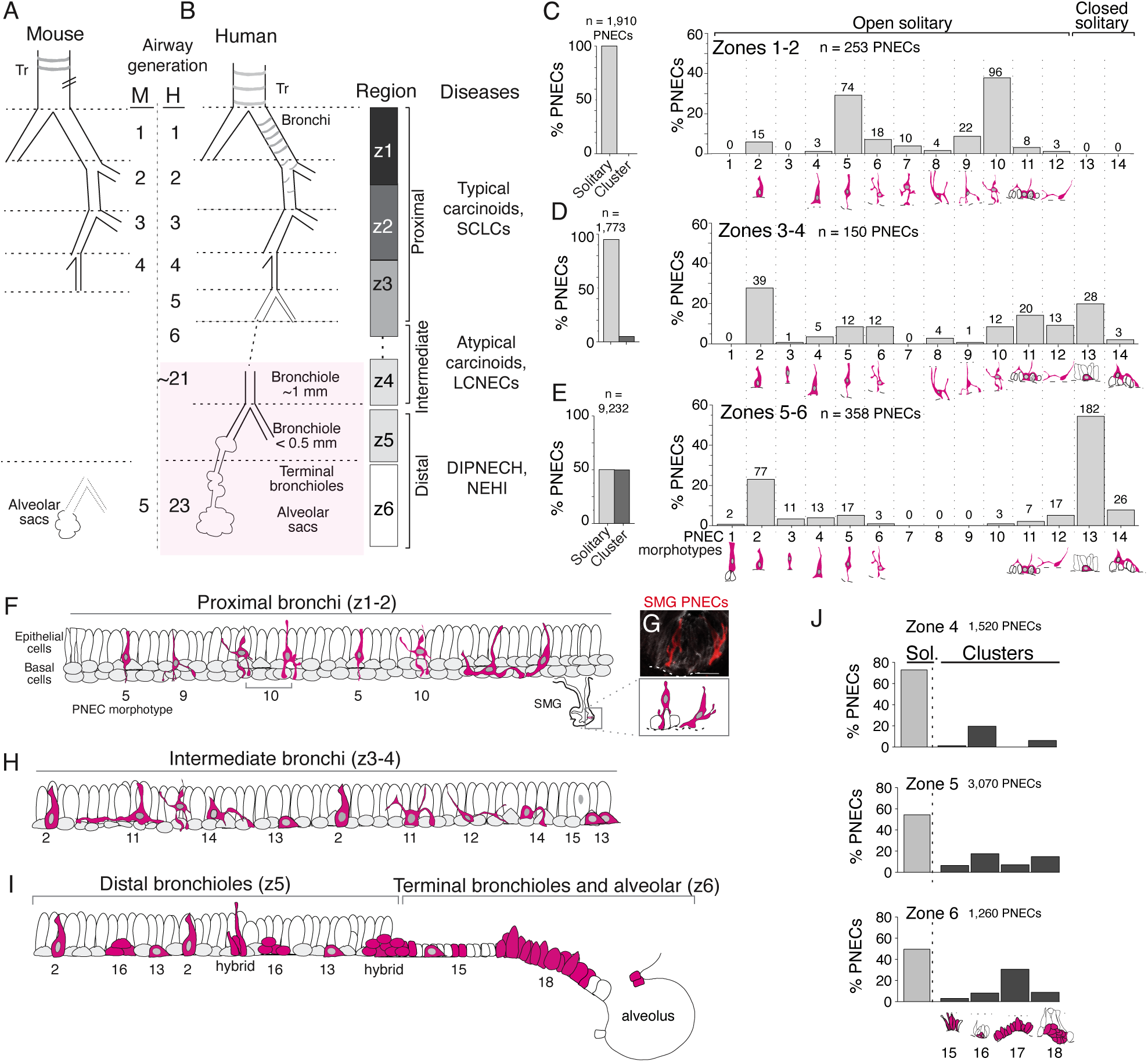
Human PNEC morphotypes vary in distribution across proximal, intermediate, and distal regions. (A) Schematic of the 4-5 airway generations (gen.) of the mouse (M) bronchial tree. (B) Schematic of the human (H) bronchial to alveolar tree. Light pink shade, regions present in the human but not the mouse lung. Human neuroendocrine diseases are commonly found in the regions indicated at right. Small cell lung cancer (SCLC); large cell neuroendocrine carcinoma (LCNEC); diffuse idiopathic neuroendocrine cell hyperplasia (DIPNECH); and neuroendocrine cell hyperplasia (NEHI). (C-E) Left, quantification of solitary and clustered human PNECs immunostained as in Fig. 2 (5 donors; n, no. of PNECs scored; see Fig. S3). Note proximal (z1-2) and intermediate (z3-4) regions were dominated by solitary PNECs, whereas distal segments show a nearly equal proportion of solitary (50%) and clustered (50%) cells. The distribution of solitary vs. clustered PNECs varied significantly across anatomic locations (two-tailed Pearson’s Chi-square test, *p* < 0.0001). Right, histograms of PNEC solitary morphotypes; number of scored PNECs of each morphotype are indicated above each bar. (F) Schematics illustrating the most common or distinct morphotypes observed within the proximal bronchi. (G) Micrograph of two complex, open PNEC morphotypes in the sub-mucosal gland (SMG). (H - I) Schematic of common or distinct morphotypes in intermediate (z3-4), distal (z5) and terminal bronchioles and alveolar regions (z6). Note: PNECs are represented more densely in all schematics than in the normal human lung bronchial epithelium, where they are typically sparse (∼1 in 500 epithelial cells). (J) Quantification of solitary vs. each clustered morphotype (see Table S2) in zones 4-6 (PNEC 15 - 18).

While PNECs spanned the entire human airway and had similar abundance in different regions, there were striking regional differences in PNEC morphotypes. This is nicely illustrated by a comparison of morphotype histograms of airway zones1/2 (Fig. 3C) vs zones 5/6 (Fig. 3E). This suggests distinct PNEC sensing and signaling modes in different regions, which is supported by the molecular studies described in the following section. Proximal bronchial PNECs (zones1/2) were exclusively solitary (Fig. 3C, left panel; Fig. S3) and open (Fig. 3C, right panel), all of them fully spanning the apicobasal epithelial plane so presumably communicating proximal luminal sensory information across the epithelium to internal cell types. The majority of these PNECs were complex, with multiple processes and extensions that can sense and signal to various external and internal sites and some laterally to other cells within the epithelium, including other complex PNECs (Fig. 2H, PNEC7). Complex PNECs in this region were dominated by “guardian cells” (PNEC10), whose basal processes surround and potentially serve as a niche for a classical (non-PNEC) basal cell. The simple PNECs in this region were almost exclusively bipolar (Fig. 3C, PNEC5). PNECs are also present in the epithelium of sub-mucosal glands, which secrete mucus and fluid to lubricate, hydrate, and protect the surface of the proximal bronchi^45^. These PNECs were also exclusively solitary and primarily open and complex morphotypes, like those on the surrounding surface epithelium (Fig. 3F,G, Table S1). However, rare closed PNECs (basaloid, morphotype PNEC13 and cells with processes, PNEC14), 12% of 65 glandular PNECs scored, were also found in the glands.

Solitary PNECs were also found in distal and terminal bronchi (zone 5) and alveoli (zone 6). However, in contrast to those of the proximal bronchi, most solitary PNECs in this region (51%) were simple and closed, the “basaloid” PNEC morphotype (Fig. 3E, PNEC13). This implies prominent sensing in this region of features that do not require luminal contact, such as mechanical cues (see below), and prominent internal signaling. Among the less common, open (apicobasal spanning) solitary PNECs found in this region, the flask cell morphotype (PNEC2) dominated. Although other simple morphotypes (e.g. pyramidal PNEC4, and bipolar PNEC5) were also found in this region, complex PNEC morphotypes were rare.

The most surprising and distinctive feature of terminal bronchi and alveoli was the discovery of PNEC clusters in this region. Indeed, clustered PNECs (50-60% of PNECs) were just as prominent as solitary PNECs (40-50%) (Fig. 3E, left panel), whereas they were absent (zones 1/2) or extremely rare (zones 3/4, see below) in more proximal airways (Fig. 3C, D, left panels). Like the solitary PNECs in this region, clustered PNECs were comprised of simple morphotypes, most commonly basaloid but some columnar (Fig. 3E, I). The closed clusters (PNEC16 and 18) were the most abundant clusters (Fig. 3J, zone 5), and those located at the very distal airway bronchioalveolar junctions were commonly hybrid, implicating these junctions as important sensing and signaling hubs (Fig. 2K, 3I). Open mini-clusters (PNEC15) were less abundant and similarly distributed between bronchiolar (z5) and alveolar (z6) regions (Fig. 3J). Classical NEBs were also found, with closed NEBs (morphotype PNEC18) more prominent in bronchioles (68%) and open NEBs (PNEC17) more prominent at the bronchoalveolar junction (75%) (Fig. 3I, J). The largest PNEC clusters (>50 PNECs) were mostly in terminal respiratory bronchioles (z6), but they also extended into the alveolar regions, many of these very large PNEC clusters curiously hybrid (Fig. S2A) with both open and closed cells.

PNECs in the intermediate bronchi (zones 3/4) were exceptionally diverse, mostly a blend of the complex and simple solitary morphotypes that dominated proximal and distal regions, respectively (Fig. 3D). The one morphotype that was markedly enriched in the intermediate region (13.3% of PNECs vs. 3.2% and 2.0% in proximal and distal regions, respectively) was complex guardian cells (PNEC11), with their long lateral extensions surrounding multiple classic airway basal cells. PNEC clusters were also found rarely in this region (5.4% of PNECs), but only in the distal portion of the region (at the transition from zone 4 to 5) and were almost exclusively mini-clusters (PNEC15 or 16, Fig. 3D,H).

These findings establish an anatomic map of PNECs along the human airways, with solitary open and complex PNECs dominating the large, proximal bronchi (zones 1/2), and simple solitary PNECs and clustered PNECs dominating the distal bronchioles (zone 5) and alveolar regions (zone 6), with intermediate bronchi (zones 3/4) as a PNEC transition zone. The disparate locations and regional segregation of PNEC morphotypes and clusters supports a model in which PNEC sensing and signaling occurs throughout the human airways but with specialized properties tailored to the distinct physiological functions of conducting airways, respiratory bronchioles, and alveoli (see Discussion).

### scRNA-seq reveals molecular diversity of human PNECs across airway regions

To explore regional differences in the expression profiles of human PNECs, we performed single cell RNA sequencing (scRNA-seq) of PNECs isolated from each of the airway regions characterized histologically above. Because PNECs are exceedingly rare and fragile, prior scRNA-seq profiling of the human lung had obtained expression profiles of only 66 adult normal human PNECs primarily from distal lung^2,15^ and intermediate bronchi^46^. Here we separately isolated each of the three histologically characterized airway regions (zones 1/2, zones 3/4, and zones 5/6), then dissected the epithelium of each region and immunopurified cells expressing epithelial (EPCAM^+^) and neural (NCAM1^+^) markers to enrich for PNECs before transcriptomic profiling (10x droplet-based scRNA-seq) then identifying PNECs in computational clusters or individual cells that expressed classic PNEC markers (*ASCL1*, *GRP*, or *CALCA*). From 11 bilateral whole donor lungs, we obtained profiles of 257 PNECs, distributed among the proximal (z1-3) and distal (z4-6) anatomical regions as shown in Fig. 4A,B.

**Figure 4.**
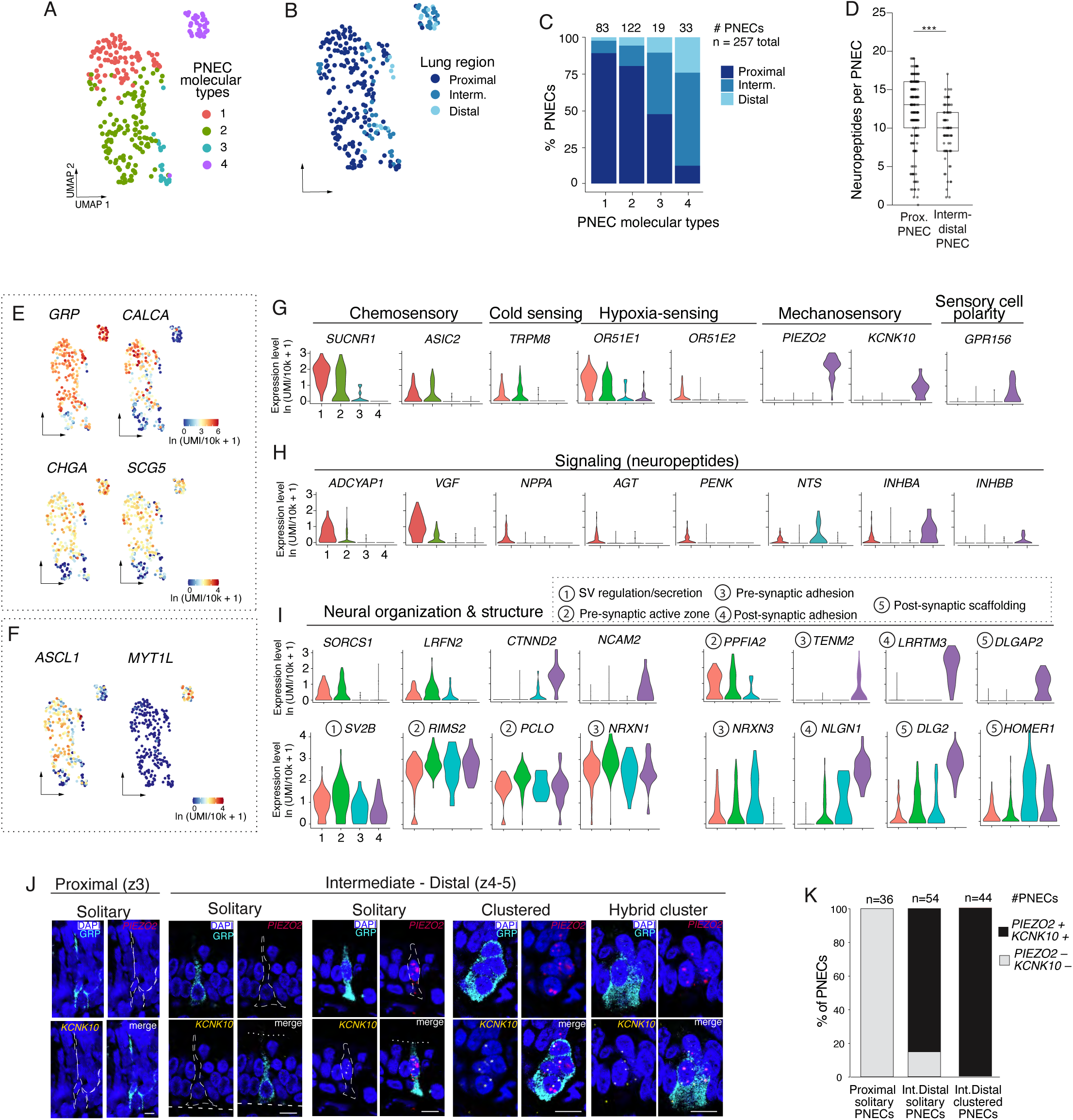
scRNA-seq identifies human PNEC molecular subtypes with distinct sensory, secretory, and synaptic profiles. (A) Computationally clustered PNEC scRNA-seq expression profiles represented by a uniform manifold approximation and projection (UMAP) (B) UMAP representation of PNECs analyzed by scRNA-seq from proximal (dark blue), intermediate (Interm., medium blue) and distal regions (light blue). (C) Quantification of PNECs from indicated regions (D) Boxplots showing the number of neuropeptide genes expressed per PNEC across proximal (Prox.), and intermediate-distal (Interm-distal) regions. P-value < 0.05, Mann-Whitney U-test. (E, F) Feature plots showing expression of canonical PNEC markers, and selected transcription factors differentially expressed across molecular subtypes. Color bar indicates log-normalized expression, calculated as ln (unique molecular identifiers (UMI) per 10,000 total UMIs +1). (G, H) Violin plots showing differential expression of sensory and signaling genes across PNEC molecular types. (I) Violin plots showing differential expression of selected neural adhesion and synaptic scaffolding genes in molecular types 1-4. Circled numbers indicate distinct functional and structural components of the synaptic zone and associated genes. Expanded analysis of synaptic genes in Fig. S4C. (J) Micrographs of representative solitary and clustered PNECs probed for *PIEZO2* and *KCNK10* expression by single molecule in situ hybridization in human lung tissue from indicated zones. Scale bar, 10 μm in all panels; dashed lines, basement membrane; dotted line, epithelial apical surface. (K) Quantification of the fraction of PNECs expressing *PIEZO2* and *KCNK10*. The number of PNECs quantified is indicated above each bar. Every mini-cluster (PNEC16) and closed NEB (PNEC18) co-expressed both mechanosensory genes while, only a minor subset (7 of 46, 15%) of solitary PNECs expressed *PIEZO2*, and ∼75% were closed type.

We detected prominent expression across the profiled PNECs of the canonical PNEC transcription factor *ASCL1,* the classical PNEC neuropeptides (NP) *GRP* and *CALCA,* and core secretory granin family genes *(CHGA* and *SCG5*) (Fig. 4E,F). Beyond the 43 NP genes previously found to be expressed among human PNECs^15^, we identified 17 additional NP genes, comprising in total ∼60% of all NP genes, most expressed in small subsets of PNECs and in diverse combinations (Fig. S4B). The newly detected NP genes included neurotensin (*NTS*), parathyroid hormone-like hormone (*PTHLH*), proenkephalin (*PENK*), tachykinin precursor 1 (*TAC1*), cortistatin (*CORT*), peptide YY (*PYY*), galanin (*GAL*), corticotropin releasing hormone (*CRH*), and urotensin 2 (*UTS2*) (Fig. S4B).

Computational subclustering of the obtained human PNEC transcriptomic profiles resolved four molecular subclusters, the first molecular subtypes of PNECs identified in any adult lung (Fig. 4A). These subtypes showed striking differences in their regional abundance along the airways. Molecular types 1 and 2 were greatly enriched from proximal airways (90%, 80%), whereas molecular type 4 was almost exclusively (88%) from intermediate and distal airways (Fig. 4B,C). Analysis of differentially expressed genes that distinguish the subclusters and targeted analysis of functionally significant gene classes imply important regional differences in PNEC sensing and signaling functions (Fig. 4G - I). Proximal PNECs expressed 35% more NPs per cell (13 ± 4.4 SD, max 19) than distal PNECs (9.6 ± 3.6 SD, max 17, p-value < 0.0005) (Fig. 4D), implying greater signaling capacity. They also showed differences in the sensing genes they expressed. For example, molecular types 1 and 2 that are prominent in proximal airways selectively expressed succinate receptor *SUCNR1*, acid-sensing receptor *ASIC2,* and olfactory receptor *OR51E2* that responds to lactate, all previously implicated in hypoxia sensing (Fig. 4G). In addition, subsets of molecular types 1 and 2 also expressed the ion channel *TRPM8*, the principal mammalian sensor of cold temperatures and menthol^47^. Molecular type 4 prominent in distal lung selectively expressed mechanosensor *PIEZO2* and mechanosensitive potassium channel *KCNK10*, suggesting specialized function of this molecular type for mechanosensing.

The molecular types also differed in the NPs they expressed. For example, *ADCYAP1* and *VGF* were expressed in molecular type 1 and *NPPA*, *AGT*, and *PENK* were selectively expressed in subsets of proximal subtype 1 PNECs (Fig. 4H). One of the newly identified PNEC NPs, neurotensin S (*NTS*), was selectively expressed in molecular type 3, whereas *INHBA* and *INHBB* were expressed in type 4. The classic PNEC NP *CALCA* was notably absent in type 4 (Fig. 4E). Type 4 was also selectively enriched for genes involved in neural morphogenesis and adhesion, and function including catenin delta-2 (*CTNND2*), which regulates dendritic branching, the neuronal cell-surface adhesion molecule (*NCAM2*), which has been shown to function in stabilizing neuronal contacts important for synapse formation. While all types expressed shared expressed genes for synaptic vesicle (SV2B) and core members of pre-synaptic active zone (*RIMS2*, *PCLO*, and *NRXN1*), each was further distinguished by selective expression of adhesion and synaptic active zone members, including core synaptic adhesion molecules teneurins (*TENM2*), the leucine-rich repeat transmembrane neuronal protein 3 (*LRRTM3*), and postsynaptic protein discs large-associated protein 2 (*DLGAP2*), a member of the post-synaptic scaffolding important for canonical synapse organization^48^ and function (Fig. 4I).

To determine whether PNEC molecular types differ in their neurosecretory and synaptic machinery, we examined five core gene expression programs governing synaptic structure and function: synaptic vesicle (SV) regulation and secretion; pre-synaptic active zone; pre-synaptic adhesion; post-synaptic adhesion; and post-synaptic scaffolding (Fig. 4I, S4C-D). Selective expression of post-synaptic density protein 93 (*DLG2*), the adhesion molecule neuroligin 1 (NLGN1) in addition to those identified by above predicts that type 4 PNECs can not only package and secrete signals locally in the lung but also express classic post-synaptic scaffolding and adhesion genes, thus likely innervated by efferent terminals. (Fig. S4B-C). While both types 3 and 4 showed enrichment of neural signaling genes, they are further distinguished by differential enrichment of neural-associated adhesion and scaffolding genes. For example, type 3 is enriched for expression of *HOMER1* and *CNTNAP2*, associated with glutamate receptor signaling and specialized neuronal membrane functional organization^49–51^, whereas type 4 is enriched for *LRRTM3* and *DLG2*, associated with canonical post-synaptic membrane scaffolding and excitatory synaptic transmission^52,53^. These findings suggest molecular heterogeneity in the machinery supporting PNEC interactions with neighboring cells. In contrast, proximal PNEC molecular types 1 and 2 prominently expressed the pre-synaptic neural scaffolding molecule Liprin-α2 (*PPFIA2*), the neural adhesion gene *LRFN2* (Leucine -rich repeat and fibronectin type II domain-containing 2), and *SORCS1*, known to recruit molecules associated with excitatory synaptic transmission (Fig. 4I). Additionally, they expressed synapsin 2 (SYN2), indicating a synaptic vesicle-enriched neuroendocrine secretory capability. This indicates that Type 1 and Type 2 PNECs may send signals locally by synaptic vesicle release, though their mechanism for regulating release appears distinct from types 3 and 4.

Together, these findings identify PNEC molecular types and show they have different abundances in proximal vs. distal airways and predict distinct sensory functions, signaling functions, and innervation patterns along the airways. It also identified differential expression among PNEC molecular types of transcription factor genes that presumably control or contribute to the type-specific gene expression programs, such as *MYT1L* expression specific to type 4 PNECs (Fig. 4F).

To locate the *PIEZO2 and KCNK10-*expressing PNECs (molecular type 4), we used multiplex single molecule fluorescence in situ hybridization and searched in intermediate and distal airways (z4-5) where a combination of solitary and clustered PNECs normally reside. PNECs were identified by immunohistochemistry for GRP, a broadly expressed PNEC peptide. Strikingly, all PNECs in each of 17 clusters observed co-expressed both mechanosensory genes (*PIEZO2* and *KCNK10)*. As predicted from the scRNA-seq analysis, proximal PNECs did not generally express *PIEZO2* or *KCNK10*; however rare *PIEZO2^+^ KCNK10^+^* PNECs were detected and they were always simple morphotypes. Complex PNECs, however, lacked expression of both *PIEZO2* and *KCNK10* (Fig. 4J,K). This morphotype-specific expression within PNECs in distal bronchioles suggests specialized sensing of mechanical stimuli localized to closed clusters, rather than broadly distributed among distal PNECs.

Among the *PIEZO2+* PNECs enriched in molecular type 4, we discovered a distinct secretory profile characterized by expression of core PNEC granule genes (CHGA, SCG2, SCG3, SCG5) but absence of the prominent neuropeptide gene, *CALCA*. This CALCA- population was significantly associated with *PIEZO2* expression. We therefore took two approaches to localize these predicted minor populations. Most PNECs of molecular type 4 did not express *CALCA*, a highly sensitive and broadly expressed PNEC gene, so the lack of *CALCA* expression was notable. We obtained a similar result using fluorescence immunohistochemistry to detect calcitonin (*CALCA*) expression. Clustered PNECs in distal airways of most donors did not express calcitonin (Fig. S5D,E), except for one donor in which most clusters did; thus, *CALCA* expression appears to be state-dependent and coordinated in distal airway clusters within an individual donor (Fig. S5D – F). We noted an additional feature of calcitonin expression in distal human bronchioles. In some hybrid clusters, the open PNEC expressed calcitonin whereas adjacent closed cells did not, suggesting that PNECs within the same cluster might have distinct sensory functions paired with specific peptide signals (Fig. 2N). This state-dependent calcitonin expression appears to be present in distal airway PNECs, but not proximal PNECs, where nearly all solitary PNECs expressed calcitonin (Fig. S5A - C).

### Mapping human PNEC proliferation induced by smoking and chronic environmental exposure

One of the best characterized PNEC functions in mouse is a progenitor/stem cell function, which can generate additional PNECs or repair the surrounding epithelium after airway injury. These stem cells (NE^stem^) comprise ∼10-15% of the cells within a NEB, intermingled with other PNECs^23^, and they can initiate small cell lung cancer (SCLC) by deletion of tumor suppressors Rb and p53 in mouse^23,25,26^. Human PNECs are presumed to initiate SCLC and other NE cell tumors and proliferative disorders, which arise at characteristic locations along the bronchial tree. However, PNECs with progenitor/stem cell function have not been identified in the normal human lung.

We searched for proliferating PNECs in the normal human lung by immunostaining human lung slices from along the human bronchial tree (as above) for nuclear protein antigen Kiel 67 (Ki67) that marks all active phases of the cell cycle. While proliferation in bronchial epithelium ranged from 0.8 to 6.7% (n = 3 donors), no Ki67-positive PNECs were detected among 2,529 scored in the proximal and distal airway zones of normal lungs (Fig. S6A, Table 3). Similar results were obtained using a more sensitive assay that detects proliferation by incorporation during DNA synthesis of the synthetic nucleotide 5-ethynyl 2’-deoxyuridine (EdU) in human lung slice cultures (see below): just two EdU+ PNECs (0.09%) were detected among 2145 scored in the cultures (Table 3). We conclude that PNECs throughout the bronchial tree of normal lungs are almost completely quiescent. Although proliferating PNECs were exceedingly rare or absent, interestingly, the classic basal cells enclosed by PNEC guardian cells (morphotypes PNEC10,11; Fig. S6C,E) were occasionally found to be proliferative (Fig. S7B,C), supporting the proposed niche function of PNEC guardian cells (Section 2).

**Table 3.** Quantification of human PNEC proliferation in normal airway regions.

| **Donor ID** | **Airway Zone** | **# PNECs** | **# Ki-67<sup>+</sup> PNECs** | **# Ki-67<sup>+</sup> non-PNEC** | **Total Epi. \*** | **% Epi. Prolif.** | **PNEC Detection Method(s)** | **Location** | **Donor Age (yrs)** |  |
|---|---|---|---|---|---|---|---|---|---|---|
| D039 | z1 | 556 | 0 | 3062 | 331915 | 0.9 | GRP | LL- Prox. | 61 |  |
| D043 | z1 | 520 | 0 | 1412 | 101389 | 1.4 | GRP | RUL- Prox. | 57 |  |
| D115 | z1 | 590 | 0 | 5057 | 75401 | 6.7 | GRP | LLL- Prox. | 23 |  |
| D125 | z1-z3 | 224 | 0 | 3789 | 81768 | 4.6 | GRP | RML- Prox. | 51 |  |
| D039 | z4-z5 | 138 | 0 | 812 | 26159 | 3.1 | UCHL1, GRP | LL- Distal | 61 |  |
| D043 | z5 | 105 | 0 | 11 | 25604 | 0.0 | GRP | RUL- Distal | 57 |  |
| D059 | z4-z5 | 97 | 0 | 1816 | 41365 | 4.4 | GRP | RML- Distal | 60 |  |
| D115 | z4-z5 | 299 | 0 | 507 | 48354 | 1.0 | GRP | LLL- Distal | 23 |  |
| Total |  | 2529 | 0 | 16466 | 731955 | 2.2 |  |  |  |  |
| **Donor ID** | **Airway Zone** | **# PNECs** | **# EdU<sup>+</sup> PNECs** | **# EdU<sup>+</sup> non-PNEC** | **Total Epi. \*** | **% Epi. Prolif.** | **PNEC Detection Method(s)** | **Location** | **Donor Age (yrs)** | **EdU Exposure (hrs)** |
| D125 | z1 | 0 | 0 | 62 | 1883 | 3.3 | GRP, UCHL1 | RUL, LUL- Prox. | 51 | 42 |
| D125 | z2 | 101 | 0 | 1470 | 56779 | 2.6 | GRP | RUL, LUL- Prox. | 51 | 24 |
| D125 | z3 | 104 | 1 | 525 | 21135 | 2.5 | GRP, UCHL1 | RUL, LUL- Prox. | 51 | 42 |
| D133 | z1 | 115 | 0 | 1337 | 22309 | 6.0 | GRP | LUL- Prox. | 64 | 22 |
| D133 | z2 | 87 | 0 | 3404 | 43302 | 7.9 | GRP | LUL- Prox. | 64 | 22 |
| D133 | z3 | 91 | 0 | 2035 | 102005 | 2.0 | GRP, UCHL1 | RUL, LUL- Prox. | 64 | 22 |
| D100 | z5 | 140 | 0 | 7 | 24589 | 0.0 | UCHL1 | RLL- Distal | 69 | 24 |
| D101 | z5 | 99 | 0 | 13 | 29003 | 0.0 | GRP, UCHL1 | LLL- Distal | 79 | 3,18 |
| D114 | z5 | 268 | 0 | 525 | 85028 | 0.6 | GRP, UCHL1 | LUL- Distal | 35 | 18 |
| D118 | z4 | 769 | 1 | 28 | 15257 | 0.2 | GRP | LUL- Distal | 39 | 40 |
| D118 | z5 | 142 | 0 | 7 | 4371 | 0.2 | GRP | LUL- Distal | 39 | 40 |
| D133 | z4 | 192 | 0 | 1580 | 40545 | 3.9 | GRP, UCHL1 | LUL- Distal | 64 | 22, 34 |
| D133 | z5 | 37 | 0 | 789 | 9487 | 8.3 | GRP, UCHL1 | LUL- Distal | 39 | 40 |
| Total |  | 2145 | 2 | 11782 | 455693 | 2.6 |  |  |  |  |

\*Total Epi. (see methods for estimation of total epithelial cell counts), RUL (right upper lobe), RML (right middle lobe), RLL (right lower lobe), LL (left lobe)

Although PNEC proliferation in normal lungs was rare or absent, we found that one or a few percent of PNECs were binucleate. Binucleate PNECs were observed in both proximal (0.8-5.4%) and distal (1-1.8%) airways, and they were exclusively of the columnar (PNEC1) and solitary bipolar (PNEC5) morphotypes (Fig. 5E, Table S3). All expressed the classic PNEC marker ubiquitin carboxy-terminal hydrolase L1 (UCHL1), but only some (8.3%) co-expressed another classic PNEC marker (GRP or CHGA) (Table S3). Like all other scored PNECs in healthy lungs, the binucleate UCHL1+ cells were Ki67-negative, indicating they were not in an active phase of the cell cycle (Table 3). Presumably they had undergone nuclear division previously without cytokinesis.

**Figure 5.**
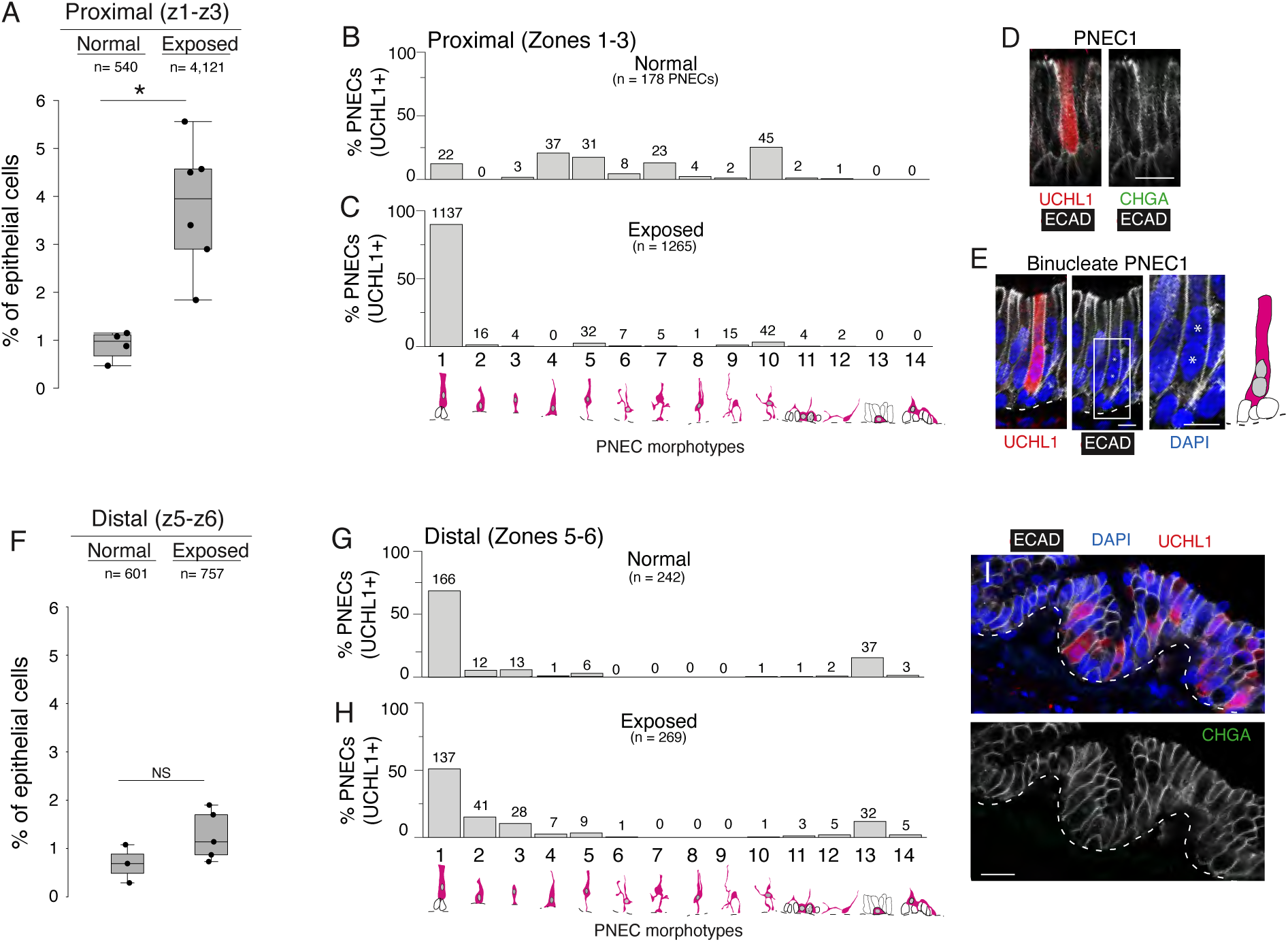
Expansion of human PNEC morphotypes induced by smoking and chronic environmental exposure. (A) Quantification of proximal (z1-3) bronchial UCHL1+ epithelial cells in normal and exposed donors. Numbers above each bar indicate the number of UCHL1+ cells analyzed from 4 normal and 6 exposed donors; p < 0.005, one-sided Mann-Whitney U-test. (B, C) Distribution of solitary PNEC morphotypes in proximal (z1-3) airways of normal vs. exposed lungs; n = 178 cells from 3 normal donors and n = 1265 cells from 3 exposed donors. (D) Micrograph of a UCHL1+/CHGA- columnar PNEC. Scale bar, 10 μm. (E) Micrograph of binucleated columnar PNEC (PNEC1); nuclei (white asterisks). Far right panel, close-up of boxed region and accompanying schematic. Scale bar, 10 μm. (F) Quantification of distal (z5-6) bronchiolar UCHL1+ solitary and clustered epithelial cells in matched normal and exposed donors. NS (not-statistically significant, p = 0.07; one-sided Mann-Whitney U-test. (G, H) Distribution of solitary PNEC morphotypes in distal (z5-6) as above. (I) Micrograph of grouped solitary UCHL1+ (red) columnar cells detected by IHC in distal airways of exposed lungs. UCHL1. Dashed lines, basement membrane. Scale bar, 20µm.

Increased abundance of PNECs or their peptides, have been found in smokers with tobacco-associated lung disease^55^ and asymptomatic smokers^56^, suggesting that repeated tobacco exposure could activate PNEC progenitors or differentiation. To determine the morphotypes and locations of PNECs increased by smoking or other inhalation injuries such as anthracosis, we used UCHL1 immunostaining to compare PNEC morphotype abundance across the airways from donors with clinical or histological evidence of extensive smoking history or other chronic exposures to that of healthy lungs from donors without evidence of such exposures. PNEC abundance was ∼4.2 fold greater in the chronic exposure lungs (3.8 ± 1.45% vs. 0.9 ± 0.31%, respectively) (Fig. 5A). However, abundance of PNECs was not increased uniformly. Rather, expansion occurred only in proximal bronchi and exclusively in a single PNEC morphotype: solitary columnar PNECs (PNEC1) (Fig. 5B-C), almost all of which were CHGA-negative (Fig. 5D). Notably, this was one of the two PNEC morphotypes that included binucleate cells in normal (unexposed) lungs (Fig. 5E). In comparison, distal bronchiolar PNEC1 did not increase in matched donors, though it was the most common solitary morphotype identified in both normal and exposed lungs (Fig. 5G-H). Interestingly, while the solitary PNEC1 cells were rare, they were frequently grouped (Fig 5I). We conclude that expansion of PNECs by chronic exposure in human lungs is specific for solitary columnar, CHGA-negative PNECs and occurs only in the proximal airways.

Despite this exposure-associated expansion of PNECs, Ki67 staining did not identify actively proliferating solitary columnar or other PNECs in the chronic exposure lungs (Table 4), suggesting that PNEC proliferation induced by exposure occurs indolently or intermittently. To detect PNECs poised for proliferation in chronic exposure lungs, we prepared lung slices from proximal and distal regions of such lungs and controls, under conditions that preserve epithelial integrity and the fragile PNECs embedded within (see Methods). We then cultured them for 1-2 days with EdU to mark cells that proliferated during culturing (Fig. 6A), visualizing PNECs by immunostaining for classical markers (UCHL1, GRP).

**Table 4.** Quantification of human PNEC proliferation in exposed airway regions.

| **Donor ID** | **Airway Zone** | **# PNECs** | **# Ki-67<sup>+</sup> PNECs** | **# Ki-67<sup>+</sup> non-PNEC** | **Total Epi. \*** | **% Epi. Prolif.** | **PNEC Detection Method(s)** | **Location** | **Donor Age (yrs)** |  |
|---|---|---|---|---|---|---|---|---|---|---|
| D103 | z1 | 452 | 0 | 425 | 20281 | 2.1 | GRP, UCHL1 | Left Main- Prox. | 35 |  |
| D123 | z1-z3 | 566 | 0 | 125 | 100196 | 0.1 | UCHL1 | RLL, LLL- Prox. | 47 |  |
| D127 | z1 | 109 | 0 | 923 | 90457 | 1.0 | GRP | LUL- Prox. | 55 |  |
| D129 | z1 | 98 | 0 | 27 | 17102 | 0.2 | GRP, UCHL1 | LLL, LUL- Prox. | 64 |  |
| D103 | z4-z5 | 382 | 0 | 279 | 43950 | 0.6 | GRP | RUL- Distal | 35 |  |
| Total |  | 1607 | 0 | 1779 | 271986 | 0.7 |  |  |  |  |
| **Donor ID** | **Airway Zone** | **# PNECs** | **# EdU<sup>+</sup> PNECs** | **# EdU<sup>+</sup> non-PNEC** | **Total Epi. \*** | **% Epi. Prolif.** | **PNEC Detection Method(s)** | **Location** | **Donor Age (yrs)** | **EdU Exposure (hrs)** |
| D123 | z2 | 499 | 395 | 5614 | 14743 | 40.8 | GRP, UCHL1 | RML, RUL- Prox. | 47 | 55 |
| D123 | z3 | 121 | 113 | 1852 | 2829 | 69.5 | UCHL1 | RML, RUL- Prox. | 47 | 55 |
| D127 | z3 | 427 | 0 | 178 | 29452 | 0.6 | UCHL1 | UCHL1 | 55 | 26, 45 |
| D129 | z1 | 133 | 118 | 1543 | 35353 | 4.7 | GRP, UCHL1 | RL, LL- Prox. | 64 | 28 |
| D129 | z3 | 102 | 72 | 243 | 16587 | 1.9 | GRP, UCHL1 | RL, LL- Prox. | 64 | 28 |
| D122 | z5 | 183 | 0 | 2153 | 21801 | 9.9 | GRP | RML- Distal | 63 | 48 |
| D129 | z4 | 781 | 0 | 1896 | 62920 | 3.0 | GRP, NCAM1 | LUL- Distal | 64 | 28, 40 |
| D129 | z5 | 58 | 1 | 40 | 15573 | 0.3 | GRP, UCHL1 | LUL- Distal | 64 | 28 |
| D103 | z4 | 538 | 4 | 347 | 110955 | 0.3 | GRP, UCHL1 | RML- Distal | 35 | 40 |
| D103 | z5 | 96 | 1 | 67 | 11261 | 0.6 | GRP, UCHL1 | RML- Distal | 35 | 40 |
| D116 | z5 | 331 | 0 | 235 | 39910 | 0.6 | GRP, UCHL1 | RML, RUL- Distal | 24 | 24 |
| Total |  | 3269 | 704 | 14168 | 361384 | 4.1 |  |  |  |  |

\*Total Epi. (see methods for estimation of total epithelial cell counts), RUL (right upper lobe), RML (right middle lobe), RLL (right lower lobe), LL (left lobe)

**Figure 6.**
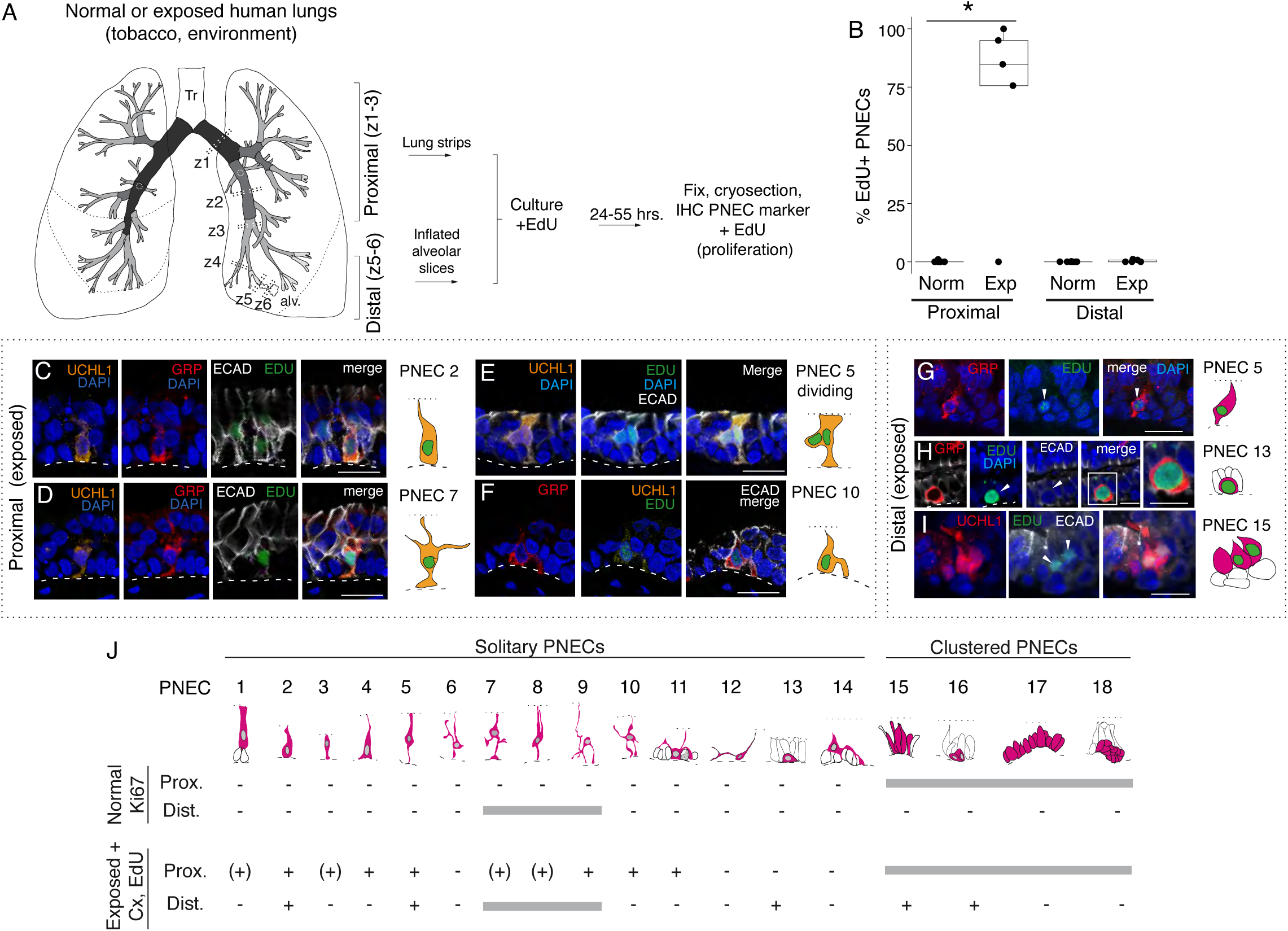
Proliferation of adult human PNEC morphotypes in chronically exposed lungs. (A) Schematic of experimental approach to detect proliferation throughout the bronchoalveolar tree. Classical and precision cut lung slices prepared from excised tissue from each zone (dashed lines) were cultured in EdU supplemented media. Distal airway (z5-6) were inflated prior to sectioning to preserve airway architecture. (B) Quantification of PNEC proliferation in lung slice cultures prepared from normal (Norm) or chronically exposed (Exp) lungs. Donor exposure information in Fig. S1B. Each dot represents a distinct donor or airway region sampled. A total of 14 donors were analyzed (donor and region-specific quantification of EdU+ cells is provided in Tables 3 and 4). (C) Single optical plane showing an EdU+ flask cell (PNEC2) in the proximal airway (z1), co-expressing UCHL1 (orange) and GRP (red). ECAD, white; basement membrane, dashed white line. Schematic and at right; color scheme is consistent across all panels below. Scale bar, 20 μm in panels. (D) Complex solitary EdU^+^ PNEC (PNEC7) with bilateral extensions. (E) Rare example of an EdU+ PNEC doublet (PNEC5, z3). (F) Representative guardian cell in the proximal airway, zone 3. (G) EdU^+^ bipolar PNEC (PNEC5) (z5-6). Scale bar, 20 μm. (H) Solitary closed EdU^+^ morphotype PNEC13 (bronchiole, z5). Far right panel, close-up of boxed region. EdU^+^ nucleus (white filled arrowhead). Scale bar, 10 μm. (I) Two EdU^+^ PNECs (indicated by white arrowheads) in distal bronchioles (z5). UCHL1 (red); EdU (green); ECAD (white). Scale bar, 20 μm. PCLSs featured in panels G-I were prepared from inflated distal human lung tissue and cultured in media supplemented with EdU for 24-48 hours. Scale, 20 μm. (J) Summary schematic of human PNEC histologic types identified in proliferation studies of proximal (Prox.) and distal (Dist.) human airways; morphotypes with rare proliferation detected (fewer than 5%) are indicated by parentheses surrounding a plus sign; gray bar (not applicable as clusters not observed in proximal airways).

In striking contrast to control healthy (unexposed) lungs in which EdU^+^ PNECs were absent or exceedingly rare (0.09%, see above), EdU incorporation was detected in most PNECs (∼80%) in slice cultures from proximal regions of most exposed donor lungs (Fig. 6B). Proliferating PNECs were most commonly the solitary flask (PNEC2) or bipolar (PNEC5) simple morphotypes (Fig. 6C, S7A), although complex solitary morphotypes (Fig. 6D, PNEC7), including guardian cells (PNEC10) also proliferated (Fig. 6F, S7B). Occasional EdU^+^ PNEC doublets were detected in these proximal airway cultures, where PNECs are normally exclusively solitary, indicating a recent proliferative event in which the daughter cells remained neighbors (Fig. 6E). PNEC proliferation was also detected in slice cultures from distal regions of exposed human lungs, although it was rare (0.2%, 6 of 3269 scored PNECs). Here too it was mostly simple, solitary PNECs that proliferated (Fig. 6G-I), but occasional complex solitary cells (Fig. S7D), mini clusters and NEBs with proliferating PNECs cells were also observed (Fig. 6I, S7E; summarized in Fig. 6J).

We conclude that human PNECs are largely or completely quiescent under homeostatic conditions, but smoking and other chronic environmental exposure poises PNECs to proliferate and leads to increased numbers of PNECs, presumably from indolent or intermittent proliferation. These effects are selective among PNEC morphotypes, most notably the simple columnar morphotype, and the effect is prominent throughout the proximal airways but rare in distal bronchioles and alveolar regions. These effects must depend on exposure quality or duration, or some other characteristic of the donor lung, because proliferation was not detected in every lung from donors with evidence of chronic exposure (Fig. 6B, Table 4).

## DISCUSSION

We have systematically mapped and characterized the structures of thousands of PNECs throughout the human lung to create the first comprehensive atlas of a rare lung cell type. Although PNECs are distributed across the entire bronchioalveolar epithelium, and at similarly rare densities throughout (0.5-0.6% of epithelial cells), this rather uniform density belies the remarkable diversity in PNEC morphotypes uncovered and their striking regional stratification revealed by our map. This cellular stratification, combined with our parallel integrated mapping of PNEC molecular types and chronic exposure-associated proliferative/progenitor activity, implies three vastly different and previously unknown sensory, signaling, and progenitor zones along the human bronchoalveolar tree (Fig. 7).

**Figure 7.**
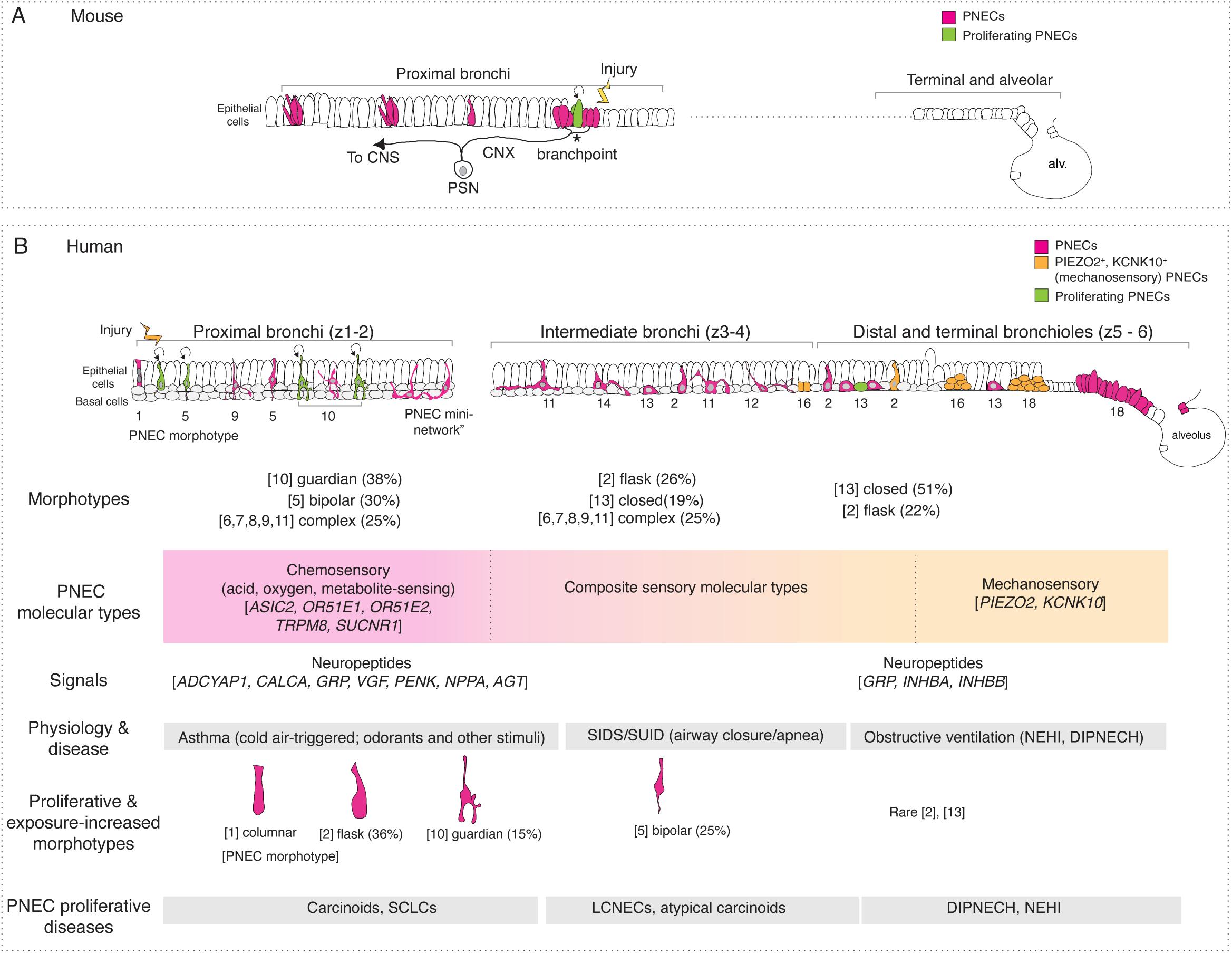
PNEC cellular, molecular, and proliferative diversity across distinct anatomic regions in the human lung. (A) Schematic of PNEC distribution in mouse lung. Note only simple morphotypes are present, and no PNECs were detected in distal bronchioles or alveoli. (B) Schematic of human PNEC morphotype diversity, molecular subtypes, and proliferation across airway regions. Note schematics do not reflect actual PNEC abundance (∼0.3-0.6% of epithelial cells), and examples of the most common morphotypes within each region are shown. PNECs in the proximal bronchi are all solitary and open. Bipolar (PNEC5) and guardian (PNEC10) are the most common morphotypes, and the most complex form (PNEC9) is concentrated in the proximal airways, though some also occur in intermediate bronchi. Intermediate bronchi show the greatest histologic diversity, with nearly every morphotype represented. Complex guardian (PNEC11) and complex closed (PNEC14) were enriched in intermediate regions. Mini clusters and NEBs were exclusively detected in distal bronchioles of normal human airways. PNEC molecular subtype 4 (*PIEZO2+/KCNK10+,* orange shade) is found in clustered PNECs of distal airways whereas, acid *(ASIC2)* and metabolite sensing-genes (*SUCNR1)* are selectively expressed in proximal PNECs. The distinct neuropeptides expressed within each region and the physiologic responses and disorders associated with PNEC proliferation and exposure-induced morphotype-specific expansion within each region is indicated.

PNECs in the large, proximal bronchi appear structurally and molecularly specialized for luminal chemosensing. Among the 18 PNEC morphotypes we resolved, PNECs in this region were exclusively the solitary and open (apicobasal spanning) morphotypes and most were the newly identified complex PNEC morphotypes (PNEC 6-12). These have multiple and branched extensions that target multiple apical (luminal), basal, and intraepithelial sites, suggesting prominent sensing and signaling by individual PNECs at and to different sites along and within the bronchial epithelium including contact with distant PNECs to form small networks of interconnected PNECs. Some extensions enwrap classical basal cells, forming niche-like structures for these airway stem cells. The processes showed subcellular compartmentalization of secretory granule proteins and neuropeptides, indicating that individual processes of a complex PNEC can have distinct sensing and signaling functions. Single cell transcriptomic profiling showed that proximal PNECs selectively expressed acid (*ASIC2*), lactate (*OR51E1*, *OR51E2*), succinate (*SUCNR1*), and cold (*TRPM8*) sensors, specializing them for detection of environmental, energy, and stress chemosensory signals.

In striking contrast, PNECs in the distal and terminal bronchioles and alveoli were almost all simple in structure, and most were closed, basal-cell-like PNECs (PNEC13), confined to the basal surface and with no luminal contact. Half of the PNECs were in clusters, which are only found in these distal and terminal regions of the human bronchoalveolar tree, and included mini-clusters of 10 or fewer PNECs (PNEC15, 16) as well as larger clusters with dozens of PNECs resembling classical NEBs (PNEC17, 18) in other species. Many of these distal PNECs appear to be not only structurally but also molecularly specialized for mechanosensing: they are dominated by the newly identified human PNEC molecular type 4 that selectively expresses mechanosensors *PIEZO2* and *KCNK10*. These *PIEZO2^+^/KCNK10^+^* PNECs were almost all closed PNEC clusters; the closed PNEC clusters in terminal bronchioles are positioned at prime locations to detect airway inflation status, since the bronchioles lack cartilage and are coupled to surrounding parenchyma. Interestingly, PNEC molecular types do not appear to map exclusively to a single morphotype because *PIEZO2^+^/KCNK10^+^* PNECs also included some open (apicobasal spanning) clusters as well as rare solitary PNECs. And, although cells within a distal PNEC cluster were generally of the same molecular type, we found rare exceptions in which isolated cells within a cluster differed from the others. We speculate that expressing dual mechanosensors and distributing them to distinct PNEC morphotypes expands the range and types of mechanical stimuli that can be sensed and interpreted by these PNECs. PNEC molecular type 4 is also enriched for classical synaptic complex genes, indicating that they are likely innervated and hence could transmit mechano-signals detected by these epithelial sensory units to pulmonary sensory neurons and the respiratory control circuit.

The third, intermediate zone bronchioles are populated by the most diverse PNEC morphologies and molecular types. While this “hybrid” region includes nearly all the PNEC morphotypes normally found in either proximal or distal human regions, there appears to be further specialization as complex solitary guardian cells (PNEC11) with extensions traversing the epithelium and surrounding neighboring basal epithelial cells are enriched in this region (zones 3-4).

Mapping of PNEC proliferation across the bronchoalveolar tree identified and localized PNEC progenitor activity. Although PNEC progenitor and stem cell activity has been extensively characterized in mice^23,54,57^, little is known about PNEC progenitor function in the human lung. Indeed, in healthy human lungs, proliferating PNECs were exceedingly rare or absent. However, in lungs from donors with a history of chronic smoke exposure or injury, we found a five-fold expansion of a single PNEC morphotype (simple columnar, PNEC1) and discovered that other PNECs, although still quiescent, are primed to proliferate, as shown by their incorporation of synthetic deoxyribonucleotides in short term cultures of human lung slices from chronic exposure lungs. For both PNEC expansion and this primed proliferation, the effects of chronic exposure were dramatic in the proximal airways but rare or absent more distally. And the primed, proliferating cells were almost all simple, solitary morphotypes (mainly flask (PNEC2) and bipolar (PNEC5). This is the first direct demonstration of the proliferative ability, and at least short-term progenitor function, of non-transformed human PNECs.

An important future application of this first human PNEC cell atlas will be to elucidate the cellular origins of PNEC-associated human lung disease. Its importance is immediately apparent for the diverse neuroendocrine proliferative disorders, which have long been known to have distinct histopathologies, clinical courses, therapies, and sites of origin (Fig. 7). We suspect that many and potentially all of these arise from PNECs we identified with primed proliferative function, with the characteristic site of origin of each disease pointing to the relevant originating cells. For example, small cell lung cancer, one of the deadliest, and recalcitrant cancers and the most aggressive neuroendocrine proliferative disorder, commonly arises in the proximal bronchi of smokers, where our map shows morphotype PNEC1 resides and where it is specifically and greatly expanded in smokers. It is an appealing alternative to recent proposals of the origin of some forms of human SCLC from basal cells^58^, rare tuft-ionocyte progenitors^59^ , or through transformation of lower-grade neuroendocrine tumors^60^. It is now imperative to identify the originating cell type for each type of neuroendocrine tumor, define its proliferative control program and determine if and how it is activated by smoking and chronic injury, then use this information to provide insights into tumor biology, diagnostics and prognostics and nominate new therapeutic targets. Our atlas will also be valuable in understanding and potentially treating other PNEC-associated lung diseases such as smokers with airway remodeling and chronic airflow obstruction that is associated with increased numbers of PNECs^55^, and the many forms of reactive lung diseases such as pathologic cold air and exercise-triggered bronchosconstriction and other variant forms of asthma^61^, as well as fixed obstructive disorders including constrictive bronchiolitis, post-infectious bronchiolitis obliterans, and respiratory bronchiolitis^62^ and sudden infant death syndrome (SIDS)^63–65^ where PNEC numbers and/or their sensing and signaling functions may be altered. There is an urgent need to understand and treat these diseases because of their large disease burden and lack of effective therapies.

Our PNEC atlas also establishes a foundation for probing the dramatic changes in PNEC morphotypes, abundance, and distribution throughout life, especially important around birth and early postnatal life when NEBs are abundant and hypothesized to facilitate the respiratory transition from fetal to postnatal life and the subsequent maturation of the respiratory circuit as the chest wall matures in the first months of life, when the risk of SIDS/SUIDS (sudden unexplained infant death) is greatest^66,67^. Thus, our approach and atlas provide a framework for exploring and elucidating human PNEC physiology and their alteration and dysfunction in respiratory diseases across the lifespan.

Our atlas revealed that human PNECs are far more complex and differ greatly from those of mouse PNECs in their anatomic locations as well as their cellular, molecular, and functional features (Fig. 7). Hence, their diverse structures, functions, and the relation to human disease could not have been predicted from mouse studies alone. In striking contrast to mouse PNECs, which reside only within the conducting airways^22–24^, human PNECs extend throughout the respiratory zones and alveolar regions (Fig. 7B). While only simple PNEC morphotypes were found in mouse lungs^15,23^, there are at least eight additional morphotypes in human including, most notably, the entire set of complex morphotypes with their various arborizations, terminal structures, and targets along and within the epithelium (Fig. 2A, S2A). And, whereas the streamlined set of PNEC morphotypes are found in just a single rather uniform proximal region of the mouse bronchoalveolar tree^22,23^, with interspersed solitary and clustered PNECs, the human lung has three distinctive PNEC regions along the full tree with the dramatic segregation of morphotypes and functions detailed above (Fig. 3, 7B). And finally, there are striking differences in PNEC progenitors. Although both mouse and human PNECs are normally quiescent and dramatically activated by chronic exposure and injury, mouse PNEC progenitor/stem cells are localized to a rare subset of PNECs within NEBs^23^, whereas the human PNECs with proliferative potential identified here were predominantly simple, solitary proximal PNECs, though rare proliferating PNECs were observed in distal PNEC clusters (Fig. 6I). These remarkable differences between the mouse and human PNEC system likely explain why it has been challenging to effectively model human PNEC physiology and diseases in mice. Our human PNEC atlas provides a gold standard against which any animal or organoid model of PNEC physiology or disease must now be compared and refined so the results in these powerful experimental systems can best be interpreted and applied to understanding human PNEC physiology and disease.

The strength of this study lies in the high resolution and organ-wide scale we achieved in mapping and characterizing an exceedingly rare cell population while preserving organ anatomy and architecture. While this study does not resolve whether some PNEC morphotypes represent dynamic structural states rather than distinct cell types, the striking regional differences in their abundance indicate most are at least stable cellular specializations differentially maintained across anatomic niches. Importantly, this atlas establishes a framework for also exploring which morphotypes identified here may be responsive to local and systemic cues. Our approach complements large-scale single cell transcriptomic and spatialomic approaches^9^ that typically do not preserve the native architecture or do so only for small portions of the organ, and simple organoid systems that do not currently recapitulate the full set of cell types and subtypes or their native gene expression or cellular context. This is especially important for rare and diverse cell types like PNECs that can exert disproportionate effects on organ physiology and disease, but whose scarcity has historically limited our ability to define their structures and functions and recognize their contributions to physiology and pathophysiology. This work provides a simple, accessible, economical approach for addressing this challenge so that rare human cell types can be studied with the level of precision previously attainable only in model organisms or cultured cells and systems. Extending this approach to other rare cell types in the human lung and across other organs and tissues could unlock the full potential of molecular cell atlases for transforming understanding of human cell biology and disease.

## Supplemental tables

Table S1. Human pulmonary neuroendocrine cell (PNEC) morphotypes, variants, and expressed markers.

Table S2. Quantification and annotation of human PNEC clustered morphotypes.

Table S3. Binucleated PNEC morphotypes

Table S4. Quantification of binucleated PNECs

## SUPPLEMENTARY FIGURE LEGENDS

**Fig S1.**
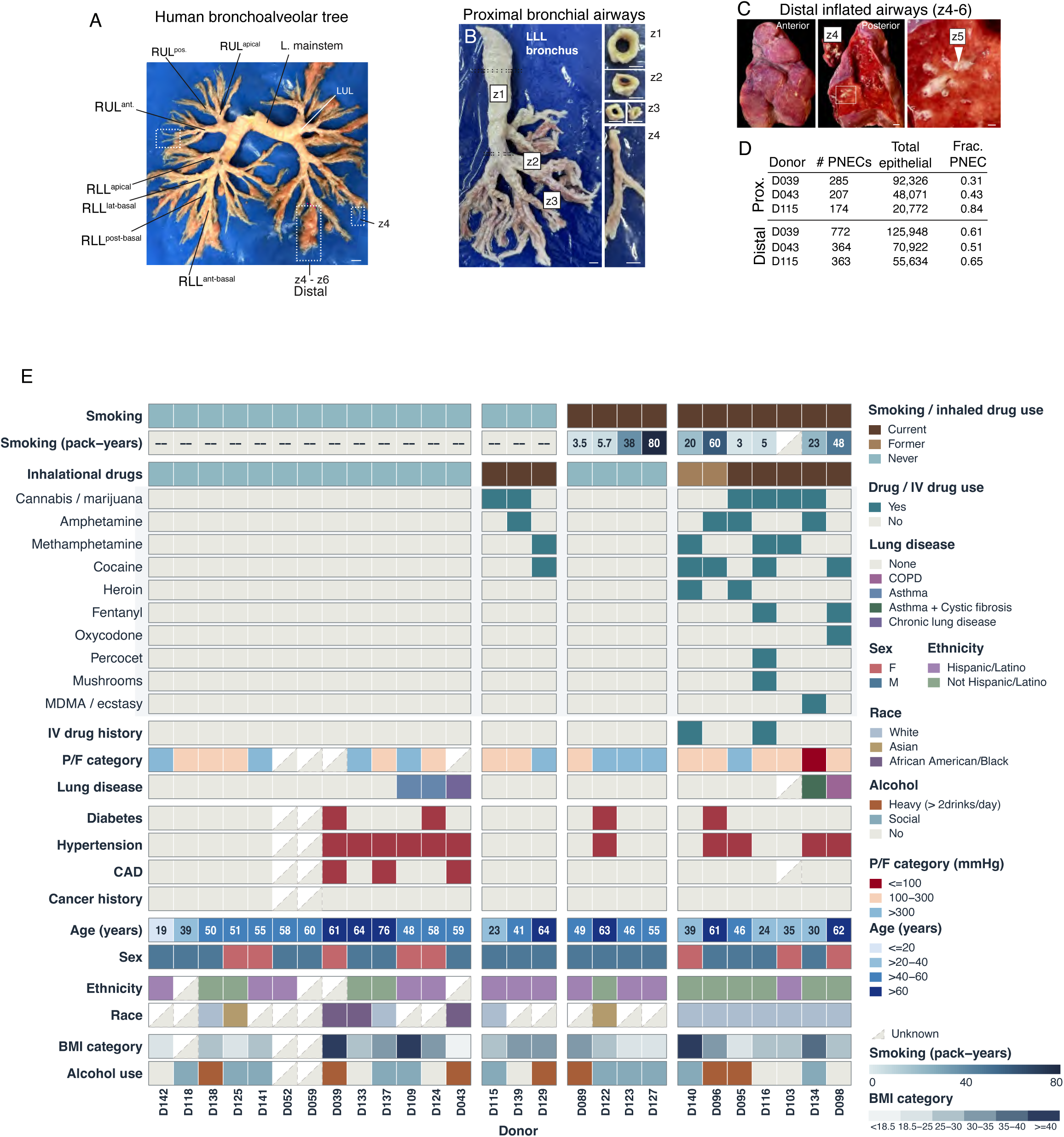
Normal human bronchial tree anatomy and their relation to distinct zones. (A) Photo of a full human bronchial tree dissection showing conducting bronchial airways and annotated bronchial segments and distal zones. Right and Left (L.) mainstem; Right upper lobe apical (RUL^apical^.); RUL anterior (RUL^ant.^); RUL posterior (RUL^pos.^); Right lower lobe apical (RLL^apical^); RLL lateral basal (RLL^lat-bas.)^; RLL posterior-basal (RLL^pos-bas^); RLL anterial basal (RLL^ant-bas.)^. Scale bar, 5 mm. (B) Human bronchial tree dissection of the left lower lobe (LLL) dissected away from the lung tissue. Scale bar, 5 mm (C) Photographs of inflated distal airways (z4–6): anterior view (left), posterior view (middle), and enlarged view of the boxed region (right). Scale bar, 1 mm. (D) Quantification of PNECs from three indicated donors. PNEC proportions (PNECs /total epithelial cells) were analyzed as paired comparisons between proximal and distal regions within each donor. (E) Summary of clinical history for normal and exposed donors.

**Fig S2.**
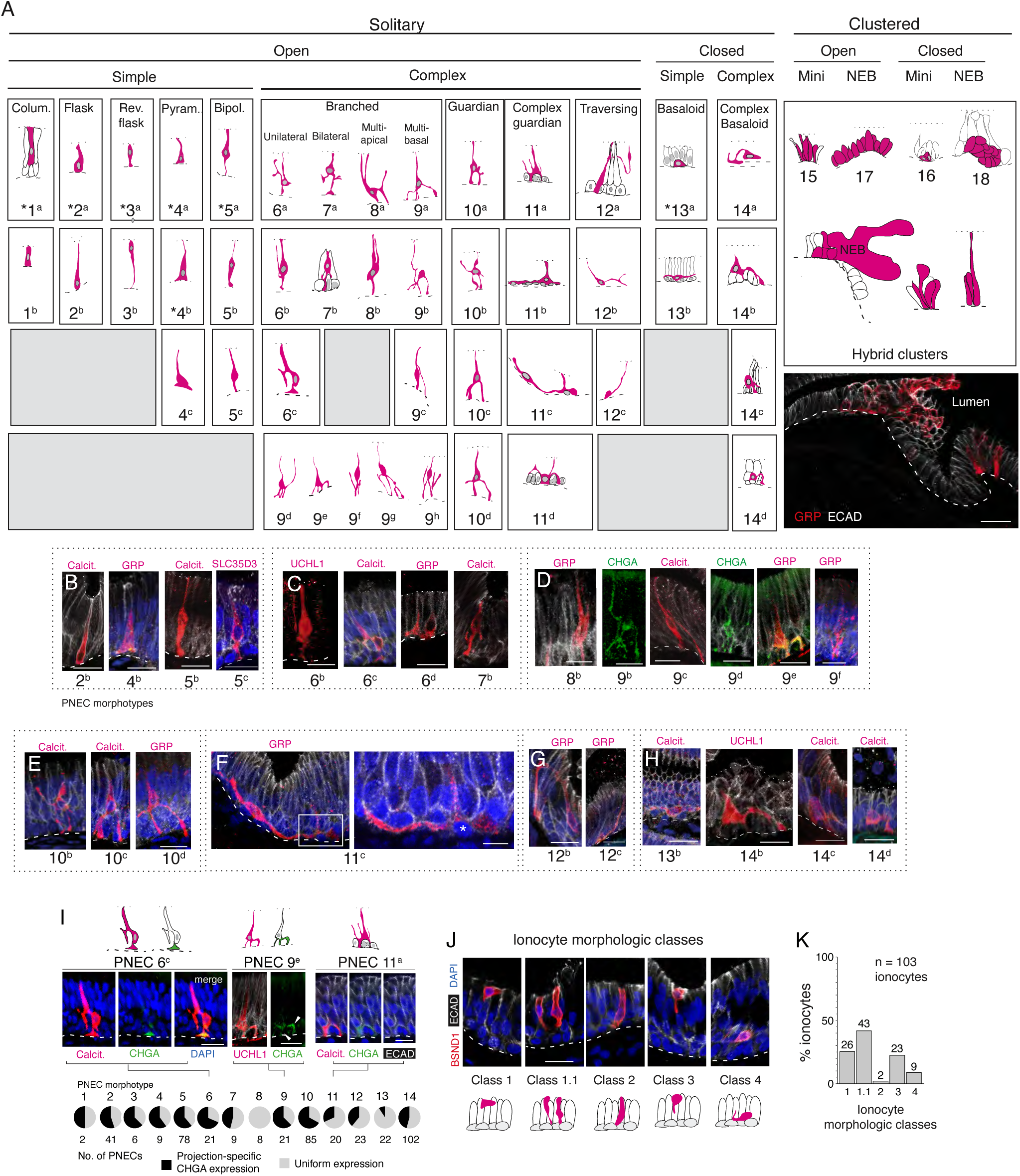
Simple and complex variants of human PNEC morphotypes. (A) Representative PNECs for each of the 18 histologic classes (PNEC1-18) are shown and variants within each class are indicated by the class number and superscript letter. The 826 reconstructed PNECs, including their anatomic location, donor origin, and unique features are described in Table S1. A representative micrograph of occasional cluster extending into lumen is shown. Note the contrast to aligned PNECs in classical NEBs. Scale bar, 20 μm in panels A - J. (B) Micrographs of simple PNEC morphotypes; corresponding schematics above each panel. Basement membrane, dashed lines; apical epithelial surface, dotted line. Scale bar, 20 μm in all panels. (C) Complex, open PNECs with branched extensions that were unilateral (PNEC6^b^ - 6^d^) or bilateral (PNEC7^b^). (D) Complex PNECs, with multi-apical (PNEC8^b^) or multi-basal (PNEC9^b^-9^f^) projections. PNECs were visualized by 3D reconstructions or maximal intensity projections to visualize the full cell morphology. (E) Guardian cells (PNEC10^b-d^) (F) Complex guardian cell variant (PNEC11^c^) is an open cell with a long, branched extension shielding a non-PNEC over 50 μm away from the cell soma (G) Traversing NE12^b^ extended a projection towards the apical surface before reversing direction and turning towards the basement membrane. PNEC12^c^ had a long extension traveling greater than 40 μm from the basal layer towards the apical surface. Scale bar, 20 μm in all panels. (H) Closed, complex PNEC variants; simple classical basaloid cell with two short basal extensions (PNEC13^b^); guardian-like cell with a single extension arched over a single neighboring epithelial cell before turning towards the basal lamina with a flared terminal (PNEC14^b-d^). s-PNECs were labeled with GRP, Calcit., SLC35D3, or UCHL1 (red), or CHGA (green). ECAD (white). (I) Examples of projection-specific CHGA expression and quantification across morphotypes. Left panel, micrograph of a complex cell (PNEC6^c^) with a branched unilateral extension and CHGA distributed to basal projection. Middle panel, a representative example of a complex multi-basal PNEC (PNEC9^a^) with focal CHGA expression at the basal extensions (white arrowhead). Right panel, a guardian cell (PNEC11^a^) also with basal projection-specific CHGA distribution. Bottom: pie charts representing proportions of PNECs with projection-specific secretory granule CHGA expression (black) or uniform co-expression (gray) with the indicated classic PNEC marker; n = # PNECs analyzed for each PNEC morphotype. Total n = 447 PNECs. (J) Representative micrographs of human bronchial ionocyte morphologic classes from proximal airways (z2-3). Ionocytes were immunostained for barttin (BSND, red), an essential subunit regulating chloride channel stability. Scale bar, 20 μm. (K) Distribution of ionocyte morphologic classes. Class 1 morphologies were most common and comprised of cuboidal cells with soma near the lumen without projections. A variant of this class (Class 1.1) had a short extension. Class 2 cells were columnar without projections. Class 3 and 4 ionocytes had a projection oriented towards the apical or basal surfaces, respectively, without contacting those surfaces. Dashed line, basement membrane (n =103 cells). Scale bar, 20 μm.

**Fig S3.**
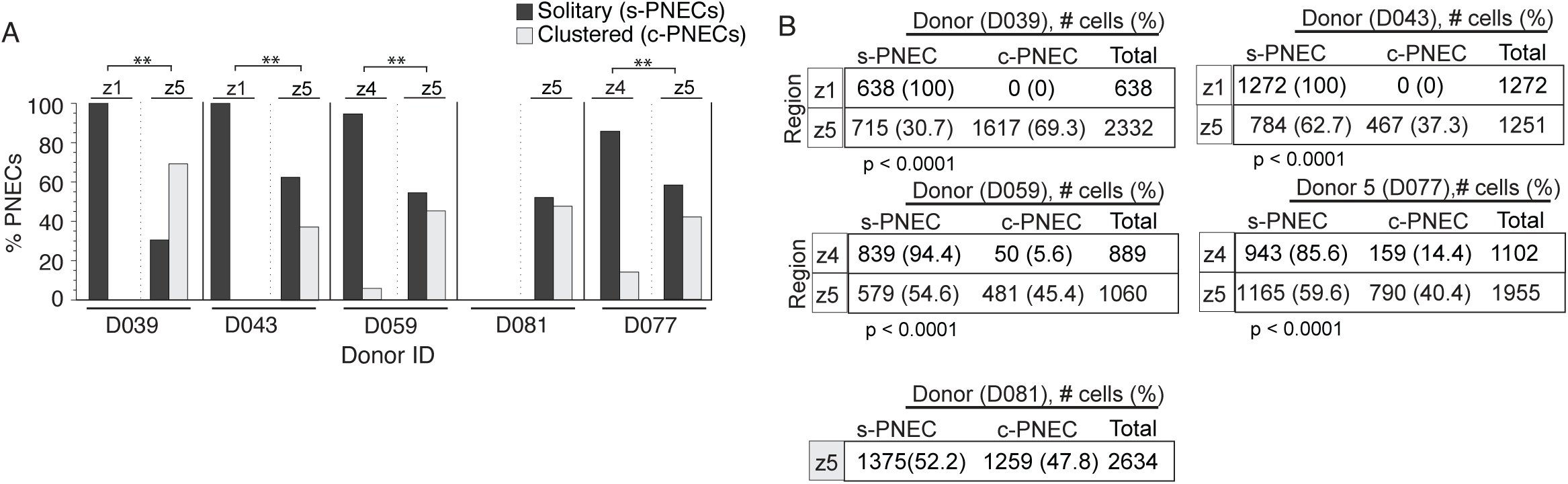
Quantification of solitary and clustered PNECs in human proximal vs. distal airways across donors. (A) Quantification of solitary (s-PNEC) and clustered (c-PNEC) PNECs in proximal, intermediate, and distal airway zone in the 5 donors described in Table 1. The fractions of s-PNECs and c-PNECs across airway regions were compared using Fisher’s exact test; asterisks indicate statistically significant differences (**, p < 0.0001). For two donors (D059 and D077), proximal bronchi were unavailable; comparison of intermediate bronchi to distal airways still showed predominantly s-PNECs (p-value < 0.0001). (B) Contingency tables showing # of solitary vs. clustered PNECs proximal/intermediate (z1 and z4) and distal (z5-z6) regions. c-PNECs were enriched distally in all four donors with matched proximal or intermediate regions (D039, D043, D059, and D077; Fisher’s exact test, p < 0.0001 for each donor). Only distal (z5) tissue was available for D081.Excised tissue from anatomic bronchial segments within each donor enabled systematic, within-donor comparisons of PNECs across distinct regions in the proximal and distal airways, thus minimizing the influence of environmental exposures that could influence PNEC organization.

**Fig. S4.**
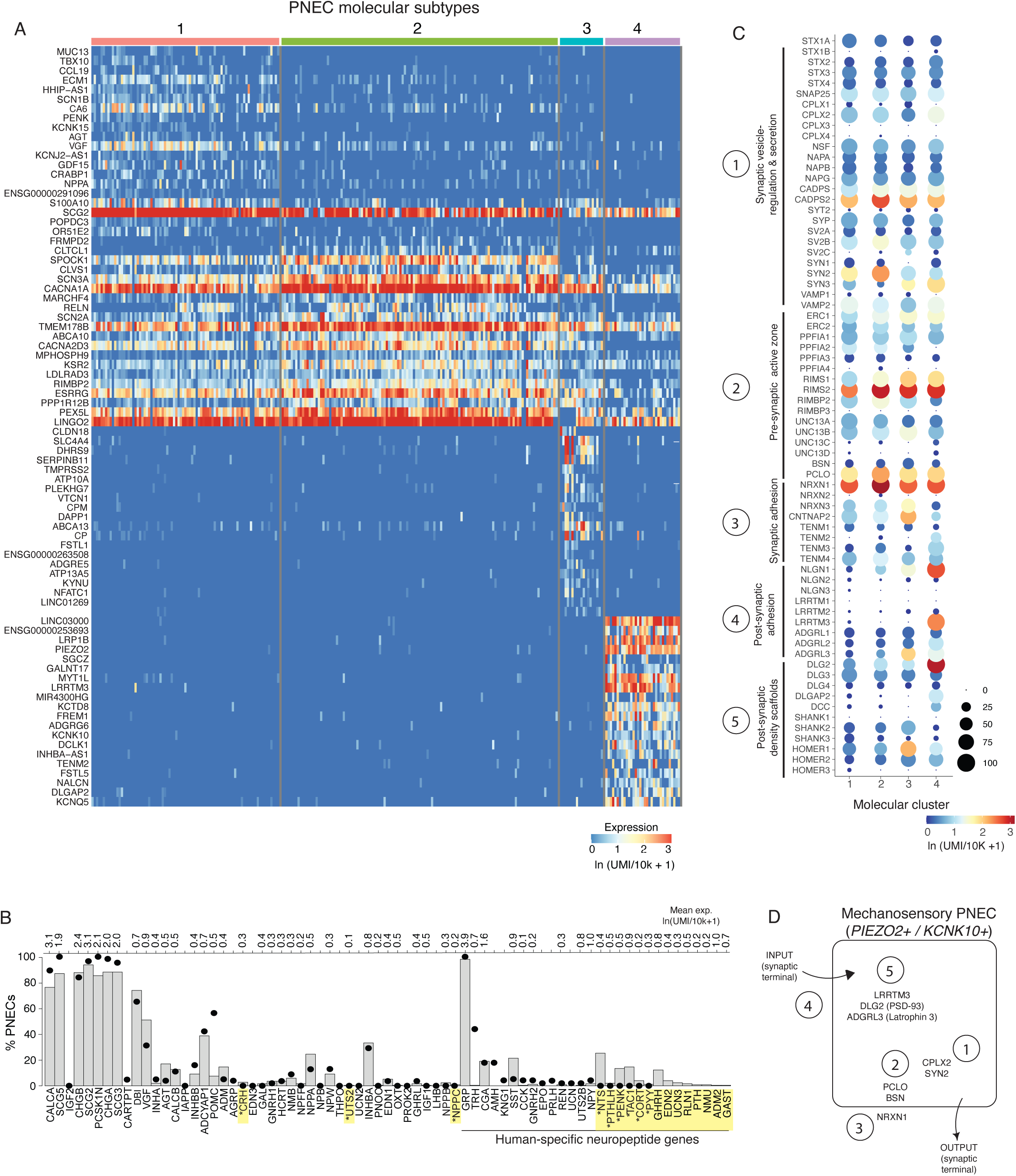
Distinct neurosensory, secretory, and synaptic gene expression profiles across molecular subtypes of human PNECs. (A) Heatmap of 257 PNECs showing top differentially expressed genes grouped by molecular cluster. (B) Quantification of neuropeptide (NP) expression across all 257 human PNECs. Genes listed in order of those most abundantly expressed in mouse lungs. Black dots indicate fraction of PNECs from the 55 distal airway human PNECs previously reported^15^. Yellow highlight (newly identified NP genes in human PNECs). Five low abundance peptidergic genes previously detected in rare distal airway human PNECs were not identified in the current dataset (*CARTPT, AGRP, PRLH, UCN,* and *UTS2B*), likely reflecting differences in sampling and scRNAseq platforms (10x droplet-based scRNA-seq vs. SMART-seq2 plate-based scRNA-seq protocol). (C) Dotplot of gene expression profiles of synaptic terminal structural and functional genes grouped into the five indicated classes across each of the 4 PNEC molecular subtypes. (D) Schematic illustration of expressed synaptic zone genes across five functional categories predicted by scRNA-seq analysis of an individual mechanosensory PNEC.

**Fig. S5.**
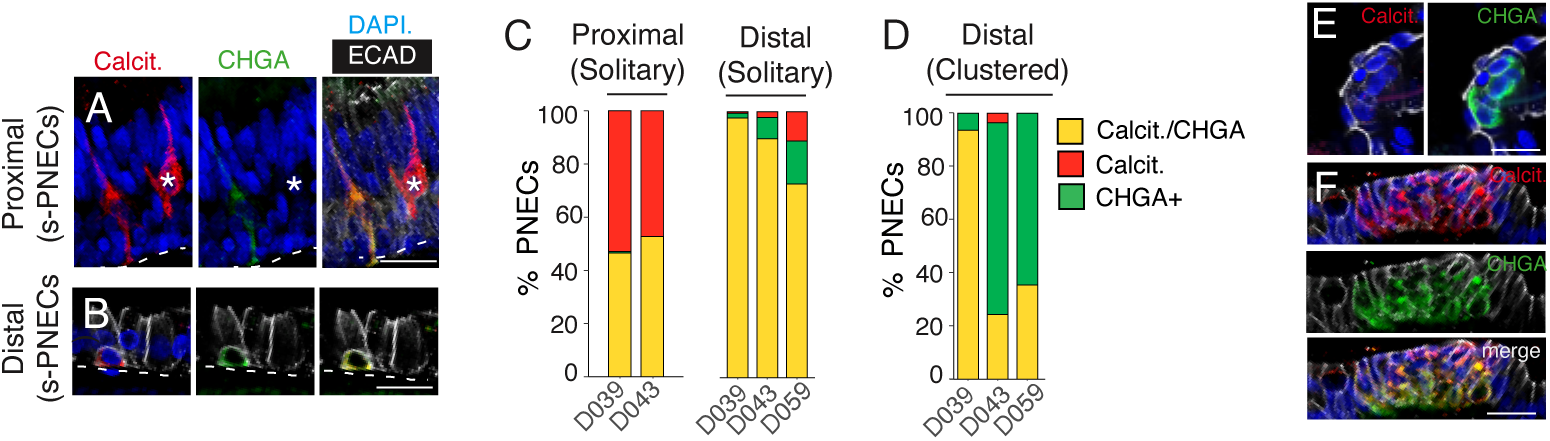
Distinct calcitonin (*CALCA*) expression patterns across human airway regions and donors. (A) Micrographs of proximal (z1) PNECs. Cell soma of a Calcit. + CHGA- PNEC (white asterisk); Scale bar, 20 μm. Basement membrane (dashed white line). (B) Small, closed PNEC in distal bronchioles (z5) uniformly co-expressing Calcitonin and CHGA. Scale bar, 20 μm. (C) Quantification of Calcit. and CHGA expression. Nearly all complex bipolar and branched s-PNECs in this region expressed calcitonin, though ∼50% lacked CHGA expression. In contrast, both peptides were expressed in nearly all distal s-PNECs from matched donors (right). In a third donor (D059) where only distal lung tissue was available, most s-PNECs (73%, 400/549) also similarly expressed both. (D) Quantification of Calcit. and CHGA expression in distal c-PNECs. More than 90% expressed both markers in D039, whereas only about 30% expressed both in D043 and D059. (E, F) Micrographs of NEBs expressing CHGA only in panel I or co-expressing both CHGA and Calcit. in panel J. Scale bar, 20 μm.

**Fig S6.**
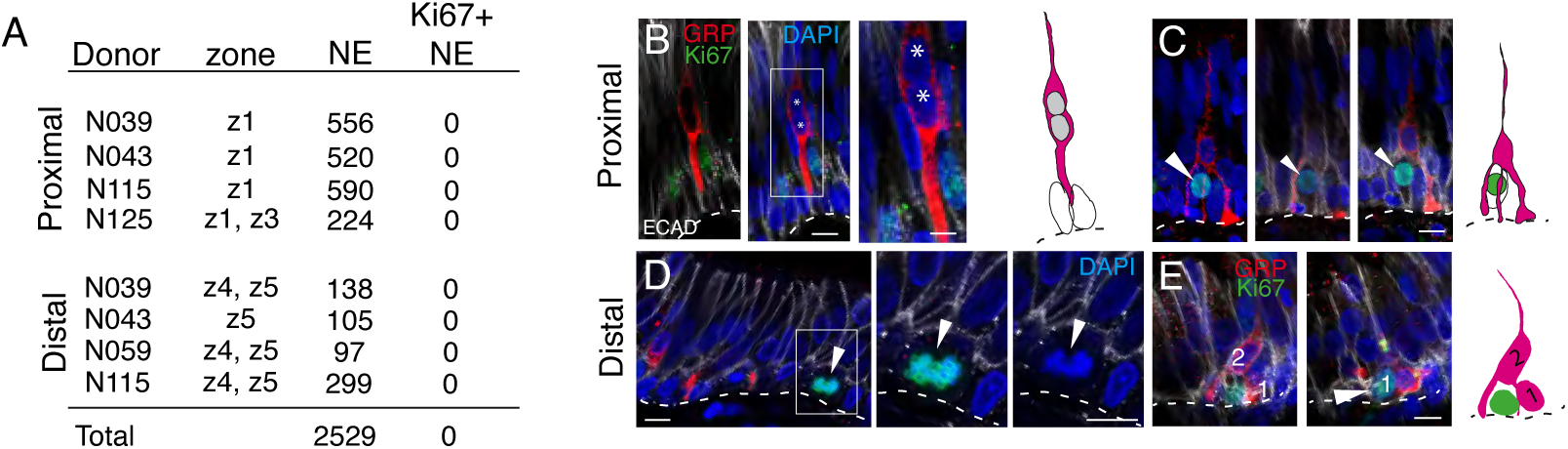
Adult human PNECs are normally quiescent. (A) Quantification of proliferation in normal proximal and distal adult human airways (additional details in Table 3). (B) Rare, binucleated (bipolar) PNEC in the proximal airway epithelium (z1) expressing GRP (red) nearby a Ki67^+^ (green) cell. E-cadherin (Ecad, white); basement membrane (white dashed line). Scale bar, 10 μm in panels B - E. (C) Solitary PNEC (guardian cell; GRP+, red) surrounding proliferating (Ki-67^+^, green) non-PNECs lining the basal surface. Left panel, maximal intensity projection showing all cell extensions. Middle and right panels, single optical planes showing left and right extensions, respectively. PNEC extensions adjacent to a proliferating cell (white arrowhead); Ki67, green. (D) Representative example of mitotic figure in a distal bronchial epithelial cell (z4); PNEC (GRP; red) and extensions in single optical plane view. Scale bar, 10 μm (right panels, close-ups of boxed region). (E) Two guardian PNECs surrounding a basal proliferating airway epithelial cell. Scale bar, 10 μm. Micrographs showing different optical planes of same NEB in the distal bronchiolar airways (z4-5) in a normal adult lung (12 NECs total in cluster); adjacent EdU+, non-PNECs (green).

**Fig S7.**
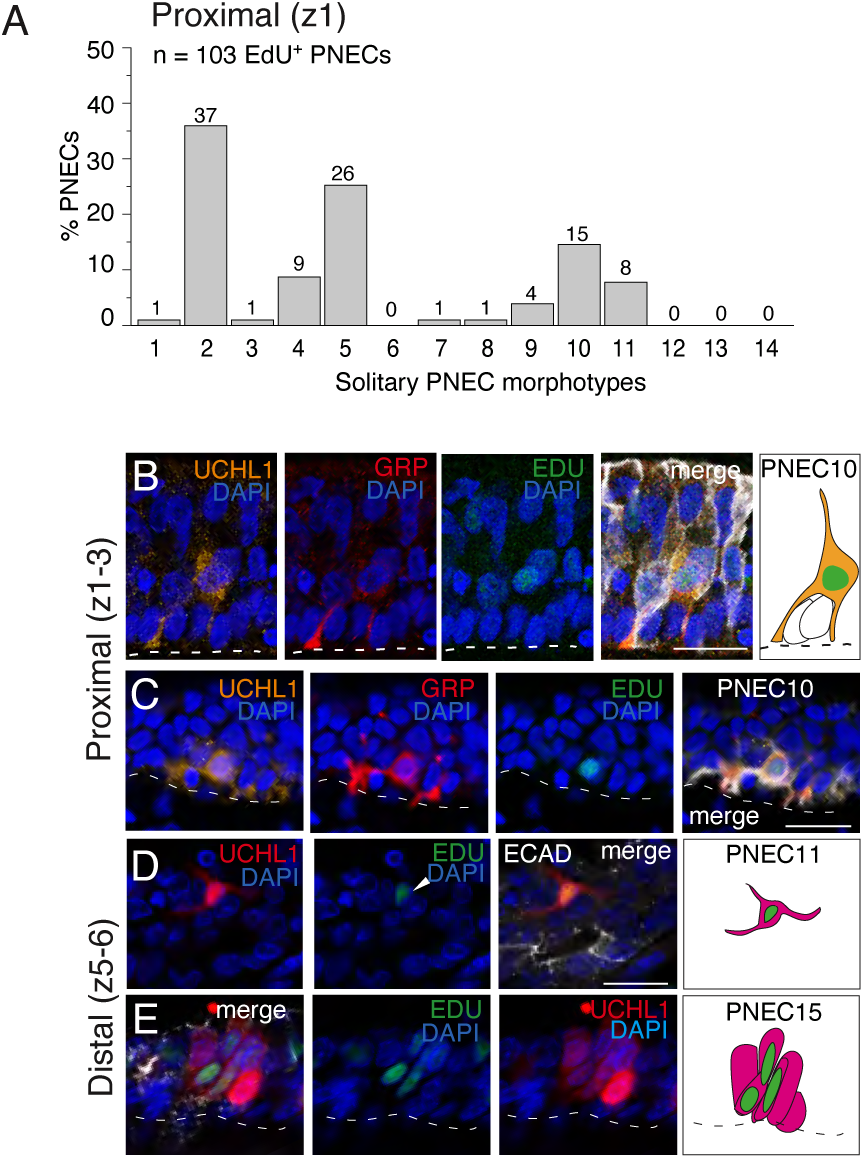
Distinct morphotypes of proliferating (EdU^+^) human PNECs. (A) Quantification of distinct EdU^+^ solitary PNEC morphotypes in donor 129. Total of 103 EdU^+^ PNECs identified in lung slice cultures, number above bar, # cells of corresponding morphotype. Total # of EdU^+^ PNECs (across donors summarized in Table 4). (B) Additional examples of proximal airway PNEC proliferation (EdU^+^) in slice culture (D129, cultured 28 hours). (C-E) Micrographs of rare distal human EdU^+^ PNECs from precision cut lung slice cultures (D103) in proximal (C) and distal s-PNEC (D) and c-PNEC (E); basement membrane (dotted lines); cell soma (filled white arrowhead). PNECs were labelled with UCHL1 (orange or red) as indicated, GRP (red); EdU (green); ECAD (white). Scale bar, 20 μm.

## EXPERIMENTAL METHODS

### Human lung tissue and donor characteristics

Human lung tissue came from two sources. Bilateral whole donor lungs were obtained through a research collaboration with Donor Network West (DNW), the second largest organ procurement organization in the United States. Donors with chronic obstructive pulmonary diseases (COPD), emphysema, interstitial lung disease, or more than 20 pack-years of smoking were excluded from the normal cohort. For the proliferation studies, we included donors with evidence of lung injury from smoking or other environmental exposure, indicated by diffuse, prominent anthracosis. The second source was wedge resections and lobectomies performed at Stanford University Hospital as part of standard clinical care; only distal regions deemed normal by pathology were analyzed. Table 1 summarizes the donors included in this study. All surgical tissues obtained for research was approved under institutional review protocol #15166.

### Isolating distinct human airway regions

In selected donors, we surveyed the bilateral bronchial tree by flexible bronchoscopy and navigated to specific subsegments to directly visualize catheter placement for distal lobule inflation with agarose. We then excised lung tissue along the airways from the inflated unit, sampling successive blocks from the bronchiole to the most proximal bronchi (i.e. right and left mainstem). From these regional blocks (∼3 x 2 x 1 cm), we prepared smaller individual blocks for precision-cut lung slices (PCLS) either using a compresstome (Precisionary; 210-0Z) or a blade. Airways at the right and left mainstem measured ∼10-12 mm in diameter, decreasing progressively with each subsequent generation. Each airway region analyzed by PCLS was characterized using classic histologic criteria, and airway zones were defined by classic anatomic segments and regions as indicated (Fig. S1).

### Lung tissue preparation

#### Proximal airway bronchial tree dissection

Starting at the trachea of intact bilateral lungs, the cartilaginous bronchi were manually palpated and separated from the surrounding interstitium to approximately the fifth branching generation (∼ zone 3 to zone 4 transition). The most proximal bronchial tree (z1-3) was then transected from the respective lung lobes. *Distal airway and lung tissue preparation:* solution of UltraPure™ low melting point (LMP) agarose (Invitrogen; 16520050) was prepared at 2% (w/v) in phosphate-buffered saline, pH 7.4 [8.0 g/L NaCl, 0.2g/L KCl, 1.44 g/L Na_2_HPO_4_, and 0.245g/L KH_2_PO_4_, (PBS), Gibco; 10-010-023]. Individual lobes were inflated with 2% LMP agarose at 37°C using a 60mL sterile syringe (Fisher Scientific; 14-955-571) fitted with a 15G blunt needle (SAI Infusion Technologies; B15-150). Airways were manually clamped around the needle during the injection to prevent backflow. The needle was then withdrawn with the clamp held in place, and the inflated lobes were placed on ice until the agarose solidified.

### Immunohistochemistry

#### Whole mount sections (200-300 μm) and PCLS (∼500 μm)

For specimens embedded in OCT compound, 200-300 μm whole-mount sections were cut on a cryostat (Leica CM3050 S) with a sterile high profile disposable blade (Leica; DB80HS) and immediately immersed in PBS inside a clear 12-well plate (Corning; 3513). Sections were washed twice in PBS to dissolve the OCT, then blocked in 5% (v/v) normal donkey serum (Jackson ImmunoResearch; 017000121) and 0.5% (v/v) Triton X-100 (Thermo Fisher Scientific; A16046.AP) in PBS (blocking buffer).

Primary antibodies, diluted in blocking buffer (STAR methods table) were applied for 48 hours at 4°C with gentle rocking. Sections were washed twice in blocking buffer, incubated with secondary antibodies in blocking buffer for 18-22 hours at 4°C with gentle rocking protected from light, and washed twice again with blocking buffer. Sections were incubated with 4’,6-Diamidino-2-Phenylindole (DAPI: Invitrogen; D1306) diluted 1:10,000 in blocking buffer for 1-2h at 4°C with gentle rocking protected from light. Sections were post-fixed in 4% PFA solution for 1.5 - 3h with gently rocking, washed twice in PBS, and stored in sterile PBS at 4°C until imaging. The same whole-mount staining protocol was used for EdU-cultured PCLS (∼500 μm) which was fixed in 4% PFA but not embedded in OCT. These were generated from fresh inflated distal lung tissue using either a high frequency oscillating blade compresstome (Precisionary; 210-0Z) or a high profile disposable blade (Leica; DB80HS).

#### Cryosections

Sections were cut at 35 μm on a cryostat (Leica CM3050 S) with a sterile disposable blade (Leica; DB80HS) and adhered to Superfrost™ Plus slides (Fisher Scientific; 22-037-246). Once the slides and hydrophobic barrier were dry, they were washed in 0.1% (v/v) Tween-20 (Thermo Fisher Scientific; AAJ20605AP) in 1× PBS (brief rinse, then 5 min in fresh solution), followed by 10 min in 0.3% (v/v) Triton X-100 in 1× PBS (wash sequence). Sections were then blocked in 800 μL of 5% (v/v) normal donkey serum and 0.3% (v/v) Triton X-100 in 1× PBS (blocking buffer) for 30 min at room temperature.

Primary antibodies were diluted in fresh blocking buffer (Table 5) and 500 μL applied per slide for 18–24 h at 4 °C in a humid staining chamber. Slides were washed as above, incubated with secondary antibodies in fresh blocking buffer (Table 5; 500 μL per slide) for 45 min at room temperature protected from light, and then incubated in DAPI diluted in 0.1% (v/v) Tween-20 in 1× PBS for 15 min, protected from light, followed by a final wash in 0.3% (v/v) Triton X-100 in 1× PBS.

Excess liquid was removed and 150 μL DAPI Fluoromount G (Electron Microscopy Sciences; 50-347-16) was applied, followed by a rectangular cover glass (Fisher Scientific; 12-541-032) seated to spread the medium evenly without trapping air bubbles. Slides dried for 1 h at room temperature, covered, before imaging and were stored long-term at 4 °C.

### Region-specific lung tissue dissociation strategy for single cell RNA sequencing

#### Proximal and intermediate bronchial (z1 - 4). Proximal and intermediate bronchi (z1–4)

The proximal and mid-bronchial regions (z1–4) were manually separated from the surrounding parenchyma and rinsed in PBS for 5–10 min to remove mucus, blood, and luminal debris. Zone 1 and 2 airways were cut into ∼5– 8 mm strips; zone 3 and 4 segments were everted with fine Graefe forceps (Fine Science Tools, 11150-10) to expose the luminal epithelium. Both were incubated in digestion medium [400 μg/mL Liberase DH (Sigma, 5401089001) and 100 μg/mL elastase (Worthington, LS006365) in RPMI (Gibco, 72400120)] at 37 °C for 30 min, with manual rotation every 2–3 min.

The epithelial layer was then brushed off with an extra-soft brush (Nimbus B0062ELFFW) and collected into a 50 mL conical tube. An equal volume of processing buffer (5% FBS in PBS) containing DNase I (200 μg/mL; Worthington, LS006344) was added and samples incubated at 37 °C for 5 min, then quenched with an equal volume of ice-cold processing buffer. Suspensions were passed through a 100 μm filter (Sigma, CLS431752), centrifuged at 300 × g for 5 min at 4 °C, resuspended in 10–40 mL processing buffer (target 10 × 10⁶ cells/mL), and centrifuged at 400 × g for 10 min at 4 °C. Pellets were resuspended in MACS buffer (0.5% BSA, 2 mM EDTA in PBS), passed through a 70 μm strainer (Fisherbrand, 22363548), centrifuged again at 400 × g for 10 min at 4 °C, and resuspended in MACS buffer with Human FcR Blocking Reagent (Miltenyi Biotec, 130-059-901) before MACS enrichment.

#### Distal bronchioles (zones 5 - 6)

Approximately 10 g of distal human lung tissue was dissected, minced, and transferred into digestion medium in gentleMACS C-tubes (Miltenyi Biotec, 130-096-334); in subsequent preparations, ∼5 g proved sufficient to reach target cell numbers. Samples were partially dissociated on a gentleMACS Dissociator (Miltenyi Biotec, 130-093-235) using the m_lung_01 program, incubated at 37 °C for 30 min, and dispersed into single-cell suspensions using the m_lung_02 program. Processing buffer containing DNase I (100 μg/mL; Worthington, LS006344) was added and the suspensions rocked gently at 37 °C for 5 min, then quenched with an equal volume of ice-cold processing buffer. Suspensions were passed through a 100 μm filter, centrifuged at 300 × g for 5 min at 4 °C, and the pellets subjected to erythrocyte lysis in either ACK lysis buffer (Gibco, A1049201) for 3 min on ice or Red Blood Cell Lysis Solution (Miltenyi Biotec, 130-094-183) for 10 min at room temperature. All buffers were kept at 4 °C thereafter. Cells were passed through a 70 μm strainer (Fisherbrand, 22363548), centrifuged at 300 × g for 5 min at 4 °C, and resuspended in MACS buffer (0.5% BSA, 2 mM EDTA in PBS) with Human FcR Blocking Reagent (Miltenyi Biotec, 130-059-901) before magnetic-activated cell sorting (MACS) enrichment.

### Human PNEC enrichment strategy

Dissociated cell suspensions were incubated with anti-EPCAM microbeads (Miltenyi Biotec, 130-061-101) according to the manufacturer’s instructions to enrich for epithelial cells. A subset of EPCAM-enriched cells was then incubated with anti-NCAM1 microbeads (Miltenyi Biotec, 130-092-981) to further enrich for PNECs. Cells were washed in MACS buffer and applied to LS columns (Miltenyi Biotec, 130-042-401) in a MACS separator (Miltenyi Biotec, 130-042-302) per the manufacturer’s protocol. Magnetically retained cells were eluted as EPCAM- or NCAM1-enriched fractions. Enriched populations were processed for flow cytometry, sorting, and single-cell RNA sequencing.

#### Fluorescence-activated cell sorting (FACS)

Enriched human lung cells were incubated with Human TruStain FcX Fc receptor blocking reagent (BioLegend, 422302) for 5 min, then stained with directly conjugated anti-human EPCAM-PE/Cy7 and/or NCAM1-BV711 at the manufacturer’s recommended concentrations for 30 min at 4 °C on a rotating platform. Cells were pelleted (300 × g, 5 min, 4 °C), washed in FACS buffer (2% FBS in PBS), and stained with SYTOX dead cell stain (Invitrogen, S34862) to assess viability. Cells were sorted on a Sony SH800S cell sorter; live cells were identified by SYTOX exclusion and sorted on EPCAM and/or NCAM1 expression. Sorted cells were collected into processing buffer and processed for single-cell RNA sequencing.

### Single-cell RNA-sequencing and analysis

Single-cell suspensions were generated independently from each anatomical region (z1–z6) of human lung tissue. Each donor–region sample was processed as a separate library: approximately 20,000–40,000 cells were loaded per reaction onto the Chromium platform (10x Genomics), and 3′ gene-expression libraries were prepared using GEM-X Single Cell 3′ v4 chemistry according to the manufacturer’s instructions (10x Genomics, CG000731). Library quality and concentration were assessed by Agilent TapeStation and Qubit and DNA analyzed by Novogene. Libraries were then converted for Ultima-compatible format using the Ultima Genomics library amplification and adapter conversion protocol for 10x Genomics libraries according to the provider’s protocol. Libraries were sequenced by Novogene on the Ultima Genomics UG 100 platform in single-end mode, with a target depth of approximately 60,000 reads per cell. scRNA-seq reads generated on the 10x Genomics Chromium platform were demultiplexed and aligned to the GRCh38.p12 human reference using Cell Ranger (v10.0.0, 10x Genomics). Samples from individual donors and anatomical zones were initially processed separately for quality control (QC) in Seurat v5.0 (R v4.5.3). Cells with fewer than 1,000 or 1,500 detected genes, or more than 15% mitochondrial transcripts, were excluded. Following QC, UMI counts were normalized with NormalizeData (scale factor 10,000, log transformation), variable genes identified with FindVariableFeatures, and expression values centered and scaled with ScaleData. Principal component analysis was performed with RunPCA, and principal components 1–30 were retained based on the inflection point in ElbowPlot. A shared nearest-neighbor graph was constructed from these components, and cells were clustered with the Louvain algorithm in FindClusters (resolution 0.8–1.0). UMAP embeddings were generated with RunUMAP for visualization.

Epithelial cell clusters were manually annotated across all donors. To balance representation of each population, we subsampled 500 cells per cell type per donor. In addition, candidate PNECs that may have been missed through clustering with other cell types were manually extracted from any cluster expressing classical PNEC genes (*ASCL1, GRP, or CALCA*). All epithelial clusters and these candidate PNECs were merged into a single dataset of 73,600 cells. Putative doublets were identified with scDblFinder, leaving 65,000 cells. Variable genes were then identified, expression values centered and scaled, and cells re-clustered as above. This yielded a single PNEC cluster of 257 cells, which was subjected to a further round of clustering to resolve four molecular subtypes.

### Single molecule in situ hybridization

Samples were fixed in 4% paraformaldehyde, embedded in OCT compound, and cryosectioned at 20 μm. Sections were processed with the RNAscope Multiplex Fluorescent Reagent Kit v2 (Advanced Cell Diagnostics, ACD; assay protocol 323100-USM) according to the manufacturer’s protocol, using the recommended pretreatment conditions for OCT-embedded tissue. Transcripts were detected with RNAscope probes for *PIEZO2* (449951-C2) and *KCNK10* (536991-C3), and Opal fluorophores were used at 1:1,500. Fluorescence images were acquired on a Leica Stellaris 8 laser-scanning confocal microscope and processed in ImageJ.

### Human Lung Tissue Cultures

#### Proximal Bronchial Tree (z1-3) Tissue Preparation

Proximal, cartilaginous airways of the tracheobronchial tree were separated from surrounding muscular and vascular tissue as described above. The intact airway tree was used to demarcate zones 1, 2, and 3 by anatomical features. The most proximal airways (zones 1 and 2) were incised longitudinally so the cylinder could be opened into a sheet with epithelium on one side and cartilage on the other, then cut into strips of approximately 10 × 3 mm along the length of the sheet. Zone 3 airways were cut into 10 mm cylindrical segments, which were then bisected longitudinally. All sections were held in cold PBS until culture.

#### Distal Airway (z4-6) Precision-Cut Lung Slice (PCLS) Preparation

Well-inflated portions of distal lung were cut by hand into sections of approximately 1 × 2 cm and ∼0.5 mm thickness. These precision-cut lung slices (PCLS) were selected to contain at least one airway visible to the unaided eye. Slices were held in cold PBS until all were ready for culture.

### Lung slice cultures

Clear 12- or 24-well culture plates with lids (Corning; 3513, 3524) were pre-coated with 200–400 µL of growth-factor-reduced, LDEV-free Matrigel (Corning; 354230) spread evenly across each well and allowed to solidify; plates for non-Matrigel cultures were left untreated. Culture medium was DMEM/F-12 with GlutaMAX (Gibco; 10565018) supplemented with 10% (v/v) fetal bovine serum (Gibco; 12676029), 1× Antibiotic-Antimycotic (Gibco; 15240062), and 10 µM 5-ethynyl-2′-deoxyuridine (EdU) from the Click-iT™ EdU Cell Proliferation Kit for Imaging (Invitrogen; C10337 or C10340).

Two tissue sections were placed per well, and 1–2 mL of medium prewarmed to 37 °C was added. Plates were cultured for 18–55 h at 37 °C, 5% CO₂, in a humidified incubator (PHCbi; MCO-170AICUVL-PA), with medium replaced every 12 h. Cultures were stopped by washing in PBS, fixing in 4% (w/v) paraformaldehyde (Electron Microscopy Sciences; 50-980-492) in PBS for 4–6 h depending on section dimensions, and incubating overnight at 4 °C in 30% (w/v) sucrose (Fisher Scientific; S5-500) in PBS.

### Quantifying cell proliferation by EdU labeling

EdU was dissolved at 10 mM (∼2.5 mg/mL) in sterile PBS, stored at −20 °C, and diluted 1,000-fold in culture medium to a working concentration of 10 µM (∼2.5 µg/mL). EdU was present in the culture medium for the entire culture period. Following fixation and immunostaining (see below), incorporated EdU alkyne was detected by click chemistry using Alexa Fluor 488 or 647 azide (Click-iT™ EdU Cell Proliferation Kit for Imaging, Invitrogen; C10337 or C10340) in the presence of a CuSO₄ catalyst. Click reactions proceeded at room temperature for 30 min in 20 µm cryosections or 3 h in 250–500 µm slices, durations determined empirically to allow full penetration of labeling reagents.

## QUANTIFICATION AND STATISTICAL ANALYSIS

### Three-dimensional reconstruction of PNECs

Individual confocal z-stack images from systematically tiled regions were analyzed plane by plane to describe the morphology of individual NE cells. For NE cells with complex, tortuous extensions, data were imported into IMARIS (Oxford Instruments, v9.7.2, build 57480) for three-dimensional rendering and detailed analysis.

### Quantification strategy

Epithelial cells were quantified from systematically acquired confocal z-stacks (1 µm z-interval; 512 × 512 to 2048 × 2048 pixels) using Zeiss Zen Black 2.3 SP1 or Leica LAS X Office 1.47.1. Epithelial cells were identified by E-cadherin immunostaining with DAPI co-detection, and all planes within a stack were quantified. Because counting every epithelial cell in every field was impractical, we derived a donor- and region-specific estimation factor for the epithelial denominator. For each systematically acquired set of z-stacks, at least 5,000 epithelial cells were counted manually and the linear length of basement membrane underlying those cells was measured, giving: epithelial estimation factor = (number of E-cadherin^+^ epithelial cells) / (linear length of epithelial basement membrane). PNECs were then counted directly in each region of interest. The linear length of basement membrane within that region was measured using the segmented line tool in Zen and multiplied by the corresponding estimation factor for the same donor, region, and condition (fixed or cultured) to approximate the total number of epithelial cells present. PNEC abundance is reported as the number of directly counted PNECs per estimated epithelial cell.

### Statistical analysis

The statistical tests, sample sizes (n), and definitions of n for each experiment are provided in the main text or corresponding figure legends. Please refer to these descriptions for details of the individual analyses.

## Acknowledgements

We thank Bhavani A. Sanagavarapu, Kyle Armstrong, Nura Othman, and the entire research team at Donor Network West for coordinating lung acquisition. We thank the donors and their families for supporting organ donation for research. We thank Professor Mark Krasnow and Krasnow lab members, Professor Julien Sage, and Professor Lance Prince for discussions and comments on the manuscript. This research was supported by funding from the Neuroendocrine Tumor Research Foundation (NETRF) and NIH/NHLBI (R01 HL172049). C.S.K. is a Tashia and John Morgridge Endowed Faculty Scholar and supported by the Maternal and Child Health Research Institute.

## Author Contributions

H.Z. and P.A., conducted the culturing experiments, imaging, scRNA-seq experiments, and performed the related analysis. P.A., D.C. conducted the morphotype quantification, imaging, and immunohistochemistry experiments and assisted in analysis. A.S. supervised the Donor Network West research team and assisted with identifying donors. C.S.K. conceived the project, reviewed all donor and patient clinical data, designed, conducted, and supervised experimental plans, analyzed data, and wrote the manuscript with input from all co-authors.

## REFERENCES

1. Litviňuková, M., Talavera-López, C., Maatz, H., Reichart, D., Worth, C.L., Lindberg, E.L., Kanda, M., Polanski, K., Heinig, M… and Teichmann, S.A. (2020). Cells of the adult human heart. Nature 588, 466–472. 10.1038/s41586-020-2797-4.

2. Travaglini, K.J., Nabhan, A.N., Penland, L., Sinha, R., Gillich, A., Sit, R.V., Chang, S., Conley, S.D., Mori, Y., Seita, J., Berry, G.J., Shrager, J.B., Metzger, R.J., Kuo, C.S., Neff, N., Weissman, I.L., Quake, S.R., and Krasnow, M.A. (2020). A molecular cell atlas of the human lung from single-cell RNA sequencing. Nature 587, 619–625. 10.1038/s41586-020-2922-4.

3. Elmentaite, R., Kumasaka, N., Roberts, K., Fleming, A., Dann, E., King, H.W., Kleshchevnikov, V., Dabrowska, M., Pritchard, S., Bolt, L… and Teichmann, S.A. (2021). Cells of the human intestinal tract mapped across space and time. Nature 597, 250–255. 10.1038/s41586-021-03852-1.

4. The Tabula Sapiens Consortium (2022). The Tabula Sapiens: a multiple organ single cell transcriptomic atlas of humans. Science 376. 10.1101/2021.07.19.452956.

5. Sikkema, L., Ramírez-Suástegui, C., Strobl, D.C., Gillett, T.E., Zappia, L., Madissoon, E., Markov, N.S., Zaragosi, L.-E., Ji, Y., Ansari, M., Arguel, M.-J., Apperloo, L., Banchero, M., Bécavin, C., Berg, M., Chichelnitskiy, E., Chung, M., Collin, A., Gay, A.C.A., Gote-Schniering, J., Hooshiar Kashani, B., Inecik, K., Jain, M., Kapellos, T.S., Kole, T.M., Leroy, S., Mayr, C.H., Oliver, A.J., Von Papen, M., Peter, L., Taylor, C.J., et al (2023). An integrated cell atlas of the lung in health and disease. Nat Med 29, 1563–1577. 10.1038/s41591-023-02327-2.

6. Jones, R.C., Krasnow, M.A., Oliveira Pisco, A., Quake, S.R., Salzman, J., Yosef, N., Mantri, M., Thieme, A., Aguirre, J., Garner, R., Guerrero, S., Harper, W., Irfan, R et al (2026). Tabula Sapiens 2.0: A comprehensive transcriptomic atlas of human cell types. Cell, S0092867426009372. 10.1016/j.cell.2026.08.010.

7. Yao, Z., Van Velthoven, C.T.J., Kunst, M., Zhang, M., McMillen, D., Lee, C., Jung, W., Goldy, J., Abdelhak, A., Aitken, M., Baker, K., Baker, P., Barkan, E., Bertagnolli, D., Bhandiwad, A., Bielstein, C., Bishwakarma, P., Campos, J., Carey, D., Casper, T., Chakka, A.B., Chakrabarty, R., Chavan, S., Chen, M., Clark, M., Close, J., Crichton, K., Daniel, S., et al (2023). A high-resolution transcriptomic and spatial atlas of cell types in the whole mouse brain. Nature 624, 317–332. 10.1038/s41586-023-06812-z.

8. Rozenblatt-Rosen, O., Stubbington, M.J.T., Regev, A., and Teichmann, S.A. (2017). The Human Cell Atlas: from vision to reality. Nature 550, 451–453.

9. Rood, J.E., Wynne, S., Robson, L., Hupalowska, A., Randell, J., Teichmann, S.A., and Regev, A. (2025). The Human Cell Atlas from a cell census to a unified foundation model. Nature 637, 1065– 1071. 10.1038/s41586-024-08338-4.

10. Thomas, K.R., and Capecchi, M.R. (1987). Site-directed mutagenesis by gene targeting in mouse embryo-derived stem cells. Cell 51, 503–512. 10.1016/0092-8674(87)90646-5.

11. Orban, P.C., Chui, D., and Marth, J.D. (1992). Tissue- and site-specific DNA recombination in transgenic mice. Proc. Natl. Acad. Sci. U.S.A. 89, 6861–6865. 10.1073/pnas.89.15.6861.

12. Gu, H., Marth, J.D., Orban, P.C., Mossmann, H., and Rajewsky, K. (1994). Deletion of a DNA Polymerase β Gene Segment in T Cells Using Cell Type-Specific Gene Targeting. Science 265, 103–106. 10.1126/science.8016642.

13. Feil, R., Brocard, J., Mascrez, B., LeMeur, M., Metzger, D., and Chambon, P. (1996). Ligand-activated site-specific recombination in mice. Proc. Natl. Acad. Sci. U.S.A. 93, 10887–10890. 10.1073/pnas.93.20.10887.

14. Boyden, E.S., Zhang, F., Bamberg, E., Nagel, G., and Deisseroth, K. (2005). Millisecond-timescale, genetically targeted optical control of neural activity. Nat Neurosci 8, 1263–1268. 10.1038/nn1525.

15. Kuo, C.S., Darmanis, S., Diaz de Arce, A., Liu, Y., Almanzar, N., Wu, T.T.-H., Quake, S.R., and Krasnow, M.A. (2022). Neuroendocrinology of the lung revealed by single-cell RNA sequencing. eLife 11, e78216. 10.7554/eLife.78216.

16. HuBMAP Consortium, Writing Group, Snyder, M.P., Lin, S., Posgai, A., Atkinson, M., Regev, A., Rood, J., Rozenblatt-Rosen, O., Gaffney, L., Hupalowska, A., Satija, R., Gehlenborg, N., Shendure, J., Laskin, J., Harbury, P., et al (2019). The human body at cellular resolution: the NIH Human Biomolecular Atlas Program. Nature 574, 187–192. 10.1038/s41586-019-1629-x.

17. Jain, S., Pei, L., Spraggins, J.M., Angelo, M., Carson, J.P., Gehlenborg, N., Ginty, F., Gonçalves, J.P., Hagood, J.S., Hickey, J.W., Kelleher, N.L., Laurent, L.C., Lin, S., Lin, Y et al (2023). Advances and prospects for the Human BioMolecular Atlas Program (HuBMAP). Nat Cell Biol 25, 1089–1100. 10.1038/s41556-023-01194-w.

18. Liu, Y., Diaz de Arce, A.J., and Krasnow, M.A. (2021). Molecular, anatomical, and functional organization of lung interoceptors. bioRxiv, 2021.11.10.468116. 10.1101/2021.11.10.468116.

19. Su, Y., Barr, J., Jaquish, A., Xu, J., Verheyden, J.M., and Sun, X. (2022). Identification of lung innervating sensory neurons and their target specificity. American Journal of Physiology-Lung Cellular and Molecular Physiology 322, L50–L63. 10.1152/ajplung.00376.2021.

20. Seeholzer, L.F., and Julius, D. (2024). Neuroendocrine cells initiate protective upper airway reflexes. Science 384, 295–301. 10.1126/science.adh5483.

21. Schappe, M.S., Brinn, P.A., Joshi, N.R., Greenberg, R.S., Min, S., Alabi, A.A., Zhang, C., and Liberles, S.D. (2024). A vagal reflex evoked by airway closure. Nature 627, 830–838. 10.1038/s41586-024-07144-2.

22. Kuo, C.S., and Krasnow, M.A. (2015). Formation of a neurosensory organ by epithelial cell slithering. Cell 163, 394–405. 10.1016/j.cell.2015.09.021.

23. Ouadah, Y., Rojas, E.R., Riordan, D.P., Capostagno, S., Kuo, C.S., and Krasnow, M.A. (2019). Rare pulmonary neuroendocrine cells are stem cells regulated by Rb, p53, and Notch. Cell 179, 403–416. 10.1016/j.cell.2019.09.010.

24. Zhang, Y., Ouadah, Y., Liu, Y., Kumar, M.E., Morck, M.M., and Krasnow, M.A. (2026). Stem cell control in the lung by an autocrine injury-activated Igf complex. Science 392, eadt1310. 10.1126/science.adt1310.

25. Park, K.S., Liang, M.-C., Raiser, D.M., Zamponi, R., Roach, R.R., Curtis, S.J., Walton, Z., Schaffer, B.E., Roake, C.M., Zmoos, A.-F., Kriegel, C., Wong, K.-K., Sage, J., and Kim, C.F. (2011). Characterization of the cell of origin for small cell lung cancer. Cell Cycle 10, 2806–2815.

26. Sutherland, K.D., Proost, N., Brouns, I., Adriaensen, D., Song, J.-Y., and Berns, A. (2011). Cell of origin of small cell lung cancer: Inactivation of Trp53 and Rb1 in distinct cell types of adult mouse lung. Cancer Cell 19, 754–764. 10.1016/j.ccr.2011.04.019.

27. Sen, T., Dotsu, Y., Corbett, V., Puri, S., Sen, U., Boyle, T.A., Mack, P., Hirsch, F., Aljumaily, R., Naqash, A.R., Sukrithan, V., and Karim, N.A. (2025). Pulmonary neuroendocrine neoplasms: the molecular landscape, therapeutic challenges, and diagnosis and management strategies. The Lancet Oncology 26, e13–e33. 10.1016/S1470-2045(24)00374-7.

28. Beasley, M.B., Yatabe, Y., Papotti, M., Cooper, W.A., Derks, J.L., Fernandez-Cuesta, L., Kasajima, A., Lantuejoul, S., Pelosi, G., Rekhtman, N., Roden, A.C., Speel, E.J.M., and Travis, W.D. (2026). IASLC Update on Classification of Pulmonary Neuroendocrine Neoplasms. Journal of Thoracic Oncology 21, 103977. 10.1016/j.jtho.2026.103977.

29. Caplin, M.E., Baudin, E., Ferolla, P., Filosso, P., Garcia-Yuste, M., Lim, E., Oberg, K., Pelosi, G., Perren, A., Rossi, R.E., Travis, W.D., and ENETS consensus conference participants (2015). Pulmonary neuroendocrine (carcinoid) tumors: European Neuroendocrine Tumor Society expert consensus and recommendations for best practice for typical and atypical pulmonary carcinoids. In Ann Oncol, pp. 1604–1620. 10.1093/annonc/mdv041.

30. Travis, W.D., Brambilla, E., Nicholson, A.G., Yatabe, Y., Austin, J.H.M., Beasley, M.B., Chirieac, L.R., Dacic, S., Duhig, E., Flieder, D.B., Geisinger, K., Hirsch, F.R., Ishikawa, Y., Kerr, K.M., Noguchi, M., Pelosi, G., Powell, C.A., Tsao, M.S., and Wistuba, I. (2015). The 2015 World Health Organization classification of lung tumors: impact of genetic, clinical and radiologic advances since the 2004 classification. Journal of Thoracic Oncology 10, 1243–1260. 10.1097/JTO.0000000000000630.

31. Young, L.R., Brody, A.S., Inge, T.H., Acton, J.D., Bokulic, R.E., Langston, C., and Deutsch, G.H. (2011). Neuroendocrine cell distribution and frequency distinguish neuroendocrine cell hyperplasia of infancy from other pulmonary disorders. Chest 139, 1060–1071. 10.1378/chest.10-1304.

32. Aguayo, S.M., Miller, Y.E., Waldron, J.A.J., Bogin, R.M., Sunday, M.E., Staton, G.W.J., Beam, W.R., and King, T.E.J. (1992). Brief report: idiopathic diffuse hyperplasia of pulmonary neuroendocrine cells and airways disease. New England Journal of Medicine 327, 1285–1288. 10.1056/NEJM199210293271806.

33. Nassar, A.A., Jaroszewski, D.E., Helmers, R.A., Colby, T.V., Patel, B.M., and Mookadam, F. (2011). Diffuse idiopathic pulmonary neuroendocrine cell hyperplasia: A systematic overview. American Journal of Respiratory and Critical Care Medicine 184, 8–16. 10.1164/rccm.201010-1685PP.

34. Boers, J.E., den Brok, J.L., Koudstaal, J., Arends, J.W., and Thunnissen, F.B. (1996). Number and proliferation of neuroendocrine cells in normal human airway epithelium. American Journal of Respiratory and Critical Care Medicine 154, 758–763.

35. Weichselbaum, M., Sparrow, M.P., Hamilton, E.J., Thompson, P.J., and Knight, D.A. (2005). A confocal microscopic study of solitary pulmonary neuroendocrine cells in human airway epithelium. Respiratory Research 6, 311. 10.1002/ar.a.10007.

36. Polak, J.M., Becker, K.L., Cutz, E., Gail, D.B., Goniakowska-Witalinska, L., Gosney, J.R., Lauweryns, J.M., Linnoila, I., McDowell, E.M., and Miller, Y.E. (1993). Lung endocrine cell markers, peptides, and amines. The Anatomical record 236, 169–171. 10.1002/ar.1092360120.

37. Mahata, S.K., O’Connor, D.T., Mahata, M., Yoo, S.H., Taupenot, L., Wu, H., Gill, B.M., and Parmer, R.J. (1997). Novel autocrine feedback control of catecholamine release. A discrete chromogranin a fragment is a noncompetitive nicotinic cholinergic antagonist. J. Clin. Invest. 100, 1623–1633. 10.1172/JCI119686.

38. Kim, T., Tao-Cheng, J.-H., Eiden, L.E., and Loh, Y.P. (2001). Chromogranin A, an “On/Off” Switch Controlling Dense-Core Secretory Granule Biogenesis. Cell 106, 499–509. 10.1016/S0092-8674(01)00459-7.

39. Shah, V.S., Chivukula, R.R., Lin, B., Waghray, A., and Rajagopal, J. (2022). Cystic Fibrosis and the Cells of the Airway Epithelium: What Are Ionocytes and What Do They Do? Annu. Rev. Pathol. Mech. Dis. 17, 23–46. 10.1146/annurev-pathol-042420-094031.

40. Lauweryns, J.M., and Peuskens, J.C. (1972). Neuro-epithelial bodies (neuroreceptor or secretory organs?) in human infant bronchial and bronchiolar epithelium. The Anatomical record 172, 471–481. 10.1002/ar.1091720301.

41. Lauweryns, J.M., and Goddeeris, P. (1975). Neuroepithelial bodies in the human child and adult lung. Am Rev Respir Dis 111, 469–476.

42. Gosney, J.R. (1992). Identification, morphology, and secretory products of hte pulmonary endocrine system. In Pulmonary Endocrine Pathology (Butterworth-Heinemann Ltd.), pp. 6–25.

43. Hoyt, R.F., Feldman, H., and Sorokin, S.P. (1982). Neuroepithelial Bodies (NEB) and Solitary Endocrine Cells in the Hamster Lung. Experimental Lung Research 3, 299–311. 10.3109/01902148209069659.

44. Gosney, J.R., Sissons, M.C., and Allibone, R.O. Neuroendocrine cell populations in normal human lungs: a quantitative study. Thorax 43, 878–882.

45. Yu, W., Moninger, T.O., Thurman, A.L., Xie, Y., Jain, A., Zarei, K., Powers, L.S., Pezzulo, A.A., Stoltz, D.A., and Welsh, M.J. (2022). Cellular and molecular architecture of submucosal glands in wild-type and cystic fibrosis pigs. Proc. Natl. Acad. Sci. U.S.A. 119, e2119759119. 10.1073/pnas.2119759119.

46. Deprez, M., Zaragosi, L.-E., Truchi, M., Becavin, C., Ruiz García, S., Arguel, M.-J., Plaisant, M., Magnone, V., Lebrigand, K., Abelanet, S., Brau, F., Paquet, A., Pe’er, D., Marquette, C.-H., Leroy, S., and Barbry, P. (2020). A Single-Cell Atlas of the Human Healthy Airways. Am J Respir Crit Care Med 202, 1636–1645. 10.1164/rccm.201911-2199OC.

47. Bautista, D.M., Siemens, J., Glazer, J.M., Tsuruda, P.R., Basbaum, A.I., Stucky, C.L., Jordt, S.-E., and Julius, D. (2007). The menthol receptor TRPM8 is the principal detector of environmental cold. Nature 448, 204–208. 10.1038/nature05910.

48. Südhof, T.C. (2012). The Presynaptic Active Zone. Neuron 75, 11–25. 10.1016/j.neuron.2012.06.012.

49. Tu, J.C., Xiao, B., Yuan, J.P., Lanahan, A.A., Leoffert, K., Li, M., Linden, D.J., and Worley, P.F. (1998). Homer Binds a Novel Proline-Rich Motif and Links Group 1 Metabotropic Glutamate Receptors with IP3 Receptors. Neuron 21, 717–726. 10.1016/S0896-6273(00)80589-9.

50. Poliak, S., Gollan, L., Martinez, R., Custer, A., Einheber, S., Salzer, J.L., Trimmer, J.S., Shrager, P., and Peles, E. (1999). Caspr2, a New Member of the Neurexin Superfamily, Is Localized at the Juxtaparanodes of Myelinated Axons and Associates with K+ Channels. Neuron 24, 1037–1047. 10.1016/S0896-6273(00)81049-1.

51. Anderson, G.R., Galfin, T., Xu, W., Aoto, J., Malenka, R.C., and Südhof, T.C. (2012). Candidate autism gene screen identifies critical role for cell-adhesion molecule CASPR2 in dendritic arborization and spine development. Proc. Natl. Acad. Sci. U.S.A. 109, 18120–18125. 10.1073/pnas.1216398109.

52. Krüger, J.M., Favaro, P.D., Liu, M., Kitlińska, A., Huang, X., Raabe, M., Akad, D.S., Liu, Y., Urlaub, H., Dong, Y., Xu, W., and Schlüter, O.M. (2013). Differential Roles of Postsynaptic Density-93 Isoforms in Regulating Synaptic Transmission. J. Neurosci. 33, 15504–15517. 10.1523/JNEUROSCI.0019-12.2013.

53. Um, J.W., Choi, T.-Y., Kang, H., Cho, Y.S., Choii, G., Uvarov, P., Park, D., Jeong, D., Jeon, S., Lee, D., Kim, H., Lee, S.-H., Bae, Y.-C., Choi, S.-Y., Airaksinen, M.S., and Ko, J. (2016). LRRTM3 Regulates Excitatory Synapse Development through Alternative Splicing and Neurexin Binding. Cell Reports 14, 808–822. 10.1016/j.celrep.2015.12.081.

54. Song, H., Yao, E., Lin, C., Gacayan, R., Chen, M.-H., and Chuang, P.-T. (2012). Functional characterization of pulmonary neuroendocrine cells in lung development, injury, and tumorigenesis. Proceedings of the National Academy of Sciences 109, 17531–17536. 10.1073/pnas.1207238109.

55. Aguayo, S.M., King, T.E., Waldron, J.A., Sherritt, K.M., Kane, M.A., and Miller, Y.E. (1990). Increased pulmonary neuroendocrine cells with bombesin-like immunoreactivity in adult patients with eosinophilic granuloma. J. Clin. Invest. 86, 838–844. 10.1172/JCI114782.

56. Aguayo, S.M., Kane, M.A., King, T.E., Schwarz, M.I., Grauer, L., and Miller, Y.E. (1989). Increased levels of bombesin-like peptides in the lower respiratory tract of asymptomatic cigarette smokers. J. Clin. Invest. 84, 1105–1113. 10.1172/JCI114273.

57. Reynolds, S.D., Hong, K.U., Giangreco, A., Mango, G.W., Guron, C., Morimoto, Y., and Stripp, B.R. (2000). Conditional clara cell ablation reveals a self-renewing progenitor function of pulmonary neuroendocrine cells. American Journal of Physiology. Lung Cellular and Molecular Physiology 278, L1256–63.

58. Ireland, A.S., Hawgood, S.B., Xie, D.A., Barbier, M.W., Lucas-Randolph, S., Tyson, D.R., Zuo, L.Y., Witt, B.L., Govindan, R., Dowlati, A., Moser, J.C., Puri, S., Rudin, C.M., Chan, J.M., Elliott, A., and Oliver, T.G. (2025). Basal cell of origin resolves neuroendocrine–tuft lineage plasticity in cancer. Preprint at Cancer Biology, 10.1101/2024.11.13.623500 https://doi.org/10.1101/2024.11.13.623500.

59. Shah, V.S., Waghray, A., Lin, B., Bhagwat, A., Monga, I., Slyper, M., Giotti, B., Kim, S., Sun, D., Xu, K., Park, E., Bairakdar, M., Xu, J., Waldman, J., Dionne, D., Nguyen, L.T., Lou, W., Cai, P., Muus, C., Sun, J., Surve, M.V., Yang, L.C.C., Rozenblatt-Rosen, O., Delorey, T.M., Saladi, S.V., Regev, A., Rajagopal, J., and Tsankov, A.M. (2025). Single cell profiling of human airway identifies tuft-ionocyte progenitor cells displaying cytokine-dependent differentiation bias in vitro. Nat Commun 16, 5180. 10.1038/s41467-025-60441-w.

60. Rekhtman, N., Tischfield, S.E., Febres-Aldana, C.A., Lee, J.J.-K., Chang, J.C., Herzberg, B.O., Selenica, P., Woo, H.J., Vanderbilt, C.M., Yang, S.-R., Xu, F., Bowman, A.S., Da Silva, E.M., Noronha, A.M., Mandelker, D.L., Mehine, M., Mukherjee, S., Blanco-Heredia, J., Orgera, J.J., Nanjangud, G.J., Baine, M.K., Aly, R.G., Sauter, J.L., Travis, W.D., Savari, O., Moreira, A.L., Falcon, C.J., Bodd, F.M., Wilson, C.E., Sienty, J.V., Manoj, P., Sridhar, H., Wang, L., Choudhury, N.J., Offin, M., Yu, H.A., Quintanal-Villalonga, A., Berger, M.F., Ladanyi, M., Donoghue, M.T.A., Reis-Filho, J.S., and Rudin, C.M. (2025). Chromothripsis-Mediated Small Cell Lung Carcinoma. Cancer Discovery 15, 83–104. 10.1158/2159-8290.CD-24-0286.

61. Holgate, S.T., Wenzel, S., Postma, D.S., Weiss, S.T., Renz, H., and Sly, P.D. (2015). Asthma. Nat Rev Dis Primers 1, 15025. 10.1038/nrdp.2015.25.

62. Barker, A.F., Bergeron, A., Rom, W.N., and Hertz, M.I. (2014). Obliterative Bronchiolitis. N Engl J Med 370, 1820–1828. 10.1056/NEJMra1204664.

63. Kinney, H.C., and Thach, B.T. (2009). The sudden infant death syndrome. New England Journal of Medicine 361, 795–805. 10.1056/NEJMra0803836.

64. Mou, H., Yang, Y., Riehs, M.A., Barrios, J., Shivaraju, M., Haber, A.L., Montoro, D.T., Gilmore, K., Haas, E.A., Paunovic, B., Rajagopal, J., Vargas, S.O., Haynes, R.L., Fine, A., Cardoso, W.V., and Ai, X. (2021). Airway basal stem cells generate distinct subpopulations of PNECs. Cell Reports 35, 109011. 10.1016/j.celrep.2021.109011.

65. Frelinger, A.L., Haynes, R.L., Goldstein, R.D., Berny-Lang, M.A., Gerrits, A.J., Riehs, M., Haas, E.A., Paunovic, B., Mena, O.J., Campman, S.C., Milne, G.L., Sleeper, L.A., Kinney, H.C., and Michelson, A.D. (2024). Dysregulation of platelet serotonin, 14–3–3, and GPIX in sudden infant death syndrome. Sci Rep 14, 11092. 10.1038/s41598-024-61949-9.

66. Moon, R.Y., Horne, R.S.C., and Hauck, F.R. (2007). Sudden infant death syndrome. The Lancet 370, 1578–1587.

67. Ducloyer, M., De Visme, S., Jarry, B., Ferrand, L., Scherdel, P., Levieux, K., Lair, D., and Guen, C.G.-L. (2024). The French registry of sudden unexpected death in infancy (SUDI): a 7-year review of available data. Eur J Pediatr 183, 4991–5000. 10.1007/s00431-024-05727-9.

